# A novel VHH-based B7-H3 CAR T-cell enhances long-term functional durability

**DOI:** 10.64898/2026.12.21.775747

**Authors:** Caitlyn van de Poll, Noël M.M. Dautzenberg, Vela Kaludjerovic, Benjamin Chalopin, Ziqin Tang, Kimberly Smit, Jade Ebbelaar, Marliek van Hoesel, Yassmine Lamkadmi, Wilbert Vermij, Claudia Y. Janda, Jasper van der Lugt, Eelco W. Hoving, Friso G.J. Calkoen, Stefan Nierkens, Annelisa M. Cornel

## Abstract

A major hurdle in the successful application of chimeric antigen receptor (CAR) T-cell therapy against pediatric central nervous system (CNS) tumors is poor T-cell persistence. Single-chain variable fragment (scFv) antibodies as antigen binding domains (ABD) can lead to tonic signaling and premature exhaustion of the CAR T-cell. Therefore, engineering single-domain antibodies (VHH) into the CAR ABD in place of scFv may improve durable function. In this study, we screened 5 novel VHH against the clinically benchmarked 376.96 scFv clone recognizing B7-H3. One VHH showed potent cytotoxicity across multiple pediatric brain tumor lines, with significantly greater activity than 376.96 at low effector-to-target ratios in DIPG models. During 21 days of repetitive tumor challenge, VHH CAR T-cells maintained tumor control and showed prolonged secretion of IFN-γ, TNF-α, granzyme-B and IL-2. Extensive immunophenotyping revealed that the two CAR T-cell products differed primarily in maintenance of an activated phenotype rather than in exhaustion marker expression, and CAR expression analysis showed a more unequal CAR surface distribution on scFv CAR T-cells. Together, these data identify this VHH-based CAR as a promising B7-H3-directed CAR candidate for clinical translation against pediatric CNS tumors.

## Introduction

Chimeric antigen receptors (CAR) are synthetic receptors comprising an extracellular antigen binding domain (ABD) linked to intracellular signaling and co-stimulatory domains. When expressed on T-cells, CARs trigger T-cell activation and cytotoxic effector function upon target recognition, independent of major histocompatibility complex (MHC) presentation.^1–4^ Despite remarkable clinical efficacy in hematological malignancies, CAR T-cell therapy has been less effective in solid tumors, where a lack of sustained persistence and function remain major limitations to achieving durable clinical responses.^1,5,6^

Most CAR constructs, including those approved for clinical use, use a single-chain variable fragment (scFv) as the antigen binding domain (ABD). Although scFvs have been highly successful in CAR design, scFv-based CARs are prone to antigen-independent receptor aggregation on the CAR T-cell surface. This can trigger continuous, low-level activation, or tonic signaling, which promotes T-cell dysfunction and impairs long-term persistence.^4,7–10^ Single-domain antibodies (VHH) are the single variable domains of heavy-chain-only antibodies that naturally occur in *Camelidae*.^4,8,9,11^ Their small size, high stability, low immunogenicity, and affinities comparable to scFv make them an attractive alternative as CAR-binding domains.^4,8,9,11^ In addition, VHH-based CAR may be less prone to surface aggregation, limiting tonic signaling and premature T-cell dysfunction.^4,8,12^ The clinical viability of VHH-based CAR T-cells has been demonstrated by ciltacabtagene autoleucel (cilta-cel), which was approved by the FDA and EMA for relapsed/refractory multiple myeloma following the CARTITUDE-1 trial.^13^

Pediatric central nervous system (CNS) tumors represent a solid tumor setting in which limited CAR T-cell persistence and lack of sustained function may restrict durable therapeutic responses. B7 homolog 3 (B7-H3, or CD276), has emerged as a promising target for CAR T-cell therapy as it is expressed across a variety of pediatric CNS tumors, and expression has been associated with poor prognosis in many cancer types.^3,5,14–16^ Although B7-H3 mRNA is highly abundant across healthy tissues, protein expression is limited to tumor cells and some immune cells, including cells within the myeloid compartment.^3,15,17,18^ The best characterized scFv binders for B7-H3-directed CAR T-cells include 376.96, TE9, and MGA271.^5–7^ Following promising pre-clinical results, multiple phase I/II clinical trials are currently evaluating B7-H3-directed CAR T-cells in a wide range of cancer types, including pediatric CNS tumors.^5,6,15,19–22^ Phase I studies in children and young adults with diffuse midline glioma and other recurrent or refractory CNS tumors (NCT04185038) have established the feasibility and tolerability of repeated intracerebroventricular administration. Clinical responses have been observed in a subset of patients, but disease progression remains frequent. Poor long-term persistence and function result in a reliance on repeated, frequent intraventricular CAR T-cell dosing for sustained disease control.

To test whether CAR T-cell functional persistence can be enhanced by utilizing VHH-based CARs, we evaluated five novel B7-H3-targeting VHHs^23^ as ABDs and benchmarked them against the 376.96 scFv, selected based on its low propensity for tonic signaling amongst clinically relevant B7-H3 scFvs.^24^ A preliminary round of testing led to selection of VHH4 and VHH5 for further investigation. In primary T-cells, VHH5 showed superior cytotoxicity in overnight assays, particularly at low effector-to-target ratios in DIPG models. Crucially, during a 21-day repetitive stimulation assay, VHH5 CAR-T maintained tumor control, effector molecule secretion, and T-cell activation across donors more effectively than 376.96. Confocal microscopy pointed towards reduced baseline CAR surface aggregation in VHH CARs. Together, these findings identify VHH5 as the lead B7-H3-targeting VHH, demonstrating that replacement of the conventional scFv ABD can overcome functional exhaustion and provide a promising strategy to enhance CAR T-cell persistence and long-term efficacy in pediatric CNS tumors.

## Results

### Selection of lead B7-H3 VHH binders

A library of B7-H3-targeting VHH was previously generated by immunization of llamas, followed by isolation and characterization of reactive VHH.^23^ From this library, five VHHs (VHH1–VHH5), spanning a range of binding affinities, were selected for evaluation as CAR ABD. The established B7-H3-targeting 376.96 scFv was included as a benchmark (**Figure 1a-c, Figure S1a VHH1-VHH3; Fang and Chalopin *et al.* (2026) VHH4-VHH5**^23^). Of all binders tested, VHH3 showed the highest affinity, followed by 376.96, VHH5, VHH4, and VHH1. VHH2 had negligible binding to recombinant B7-H3 protein. Each binder was cloned into a second-generation CAR backbone containing a CD28 transmembrane domain and 4-1BB co-stimulatory domain (**Figure S1b**).

**Figure 1-.**
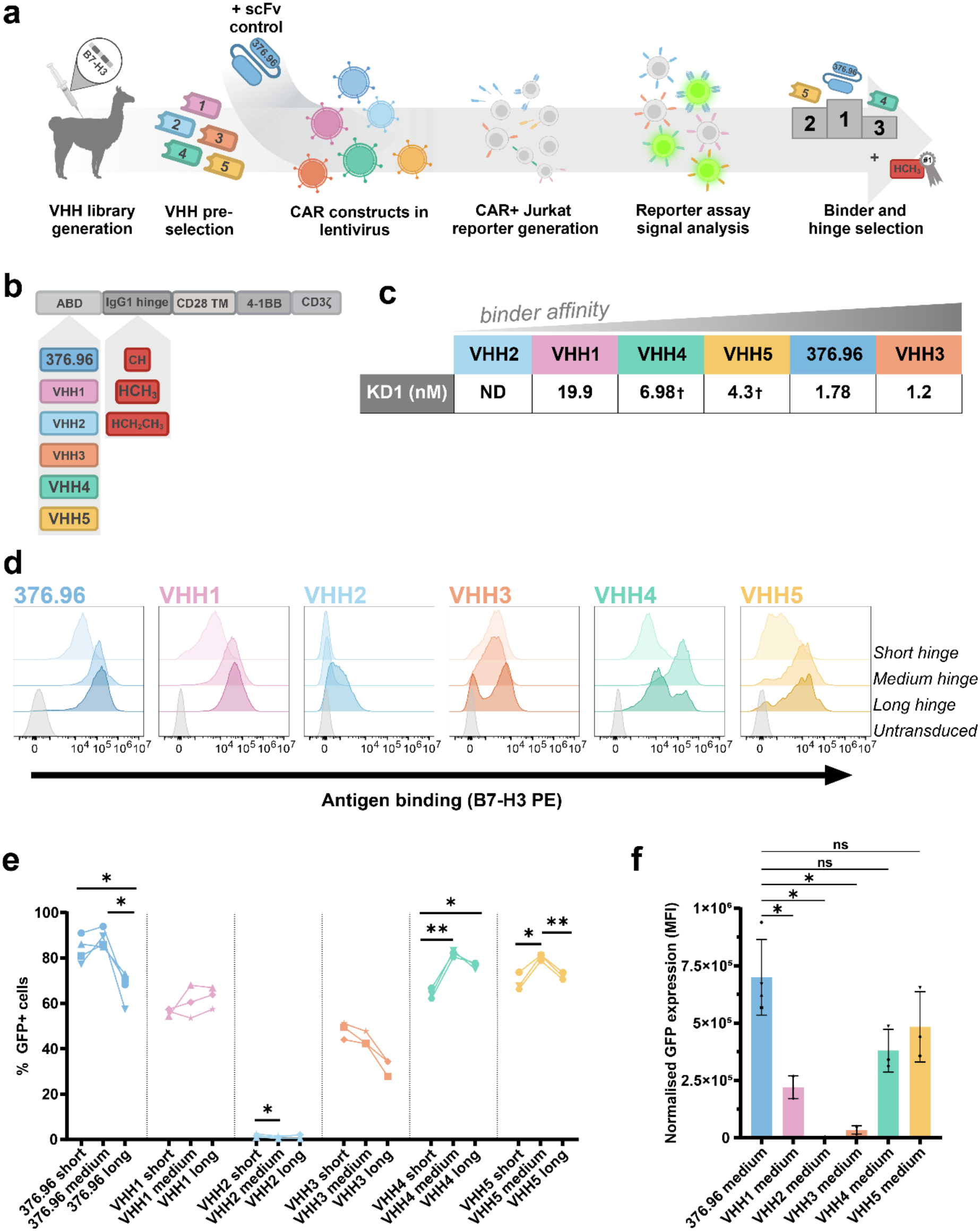
Screening novel B7-H3–directed VHH binders and hinge architectures identifies lead CAR candidates. **(a)** Schematic overview of the selection pipeline, from llama immunization and VHH library generation to NFAT reporter assays and lead construct selection. **(b)** Structure of all evaluated second-generation CAR constructs, featuring a variable antigen-binding domain (ABD), IgG1-derived hinge (short/medium/long)^25^, CD28 transmembrane domain, and 4-1BB/CD3z intracellular signaling domains. Bold text indicates the ABDs and hinges selected in this study. **(a), (b)** Created with BioRender.com. **(c)** Binding affinity, expressed as the equilibrium dissociation constant (KD1, nM) of each candidate binder for 4Ig B7-H3 protein as determined by SPR, arranged in order of affinity (low to high, left to right). ND = not detected. † Affinity data for VHH4 and VHH5 originally reported by Fang and Chalopin et al. (2026)^23^, as ‘621’ and ‘636’, respectively. **(d)** Flow cytometry histograms depicting binding of Jurkat NFAT-GFP reporter lines transduced with short, medium, or long hinge CAR constructs (shaded gradient from light to dark) to recombinant B7-H3 protein (PE-labeled). Untransduced Jurkat NFAT-GFP reporter cells serve as negative controls, unstained VHH4-short used for VHH4 negative control. **(e)** Percentage of GFP+ Jurkat NFAT-GFP reporter cells following overnight stimulation with plate-bound recombinant B7-H3 protein across short, medium, and long hinge constructs. Individual datapoints indicate independent experiments; n=4 376.96 constructs, n=3 all VHH constructs. Statistical significance within binder groups was determined using repeated measures one-way ANOVA with Geisser-Greenhouse correction, followed by Tukey’s multiple comparisons tests. * *p*<0.05; ** *p*<0.01; not significant *p*≥0.05 (not shown). 376.96 = dark blue, VHH1 = pink, VHH2 = light blue, VHH3 = orange, VHH4 = green, VHH5 = yellow. **(f)** Intensity of GFP expression (MFI) of medium hinge CAR constructs following overnight B7-H3 stimulation, normalized to matched unstimulated conditions. Data are shown as mean ± SEM; individual datapoints indicate independent experiments; n=4 376.96 constructs, n=3 all VHH constructs). Statistical significance relative to the 376.96 scFv benchmark was determined using Welch’s ANOVA and Dunnett’s T3 multiple comparisons test. * *p*<0.05; ns = not significant (p≥0.05). 376.96 = dark blue, VHH1 = pink, VHH2 = light blue, VHH3 = orange, VHH4 = green, VHH5 = yellow.

To select the binder with the highest efficacy for CAR T-cell therapy, we first addressed the impact of using three IgG1-derived hinges across the binders: short (CH), medium (HCH_3_), and long (HCH_3_CH_3_) (**Figure 1b**). The resulting 18 CAR constructs were expressed in Jurkat NFAT-GFP reporter cells. B7-H3 binding varied substantially across binder and hinge length combinations (**Figure 1d**). As expected by negligible affinity in SPR (surface plasmon resonance), VHH2 CARs showed the weakest binding to B7-H3, despite confirmed CAR surface expression (**Figure S1c**).

To address the functional impact of hinge length, we evaluated the CAR activation potential based on NFAT reporter induction upon exposure to plate-bound B7-H3. With the exception of VHH2, all binders induced NFAT activation, and hinge configuration significantly affected signaling for most binders (**Figure 1e**). The binders with the highest overall potency – 376.96, VHH4, and VHH5 – showed the highest activation in medium hinge constructs. Comparing the activation potency of medium hinge constructs against the benchmark scFv binder, 376.96, revealed that only VHH4 and VHH5 yielded comparable percentages of NFAT-positive cells (**Figure S1d**), with comparable activation intensity (**Figure 1f**), whereas the remaining VHHs were significantly less active. Notably, the highest-affinity binder, VHH3, did not show the strongest CAR activation, indicating that affinity of the binder alone did not predict functional performance in the CAR context. Based on these results, VHH4, VHH5, and 376.96, all containing the medium hinge configuration, were selected for further *in vitro* functional validation.

### VHH CAR T-cells target pediatric CNS tumor cells *in vitro*

Primary human T-cells from healthy donors were transduced with the selected VHH4, VHH5, and 376.96 constructs and sorted to yield pure CAR-positive populations (**Figure 2a**). CAR expression across donors was comparable (**Figure 2b**), and most cells were single positive for either CD4 or CD8 (**Figure S2a**). To assess short-term cytotoxicity against pediatric CNS tumor entities of high clinical interest, CAR T-cells were co-cultured for 24 hours with two diffuse intrinsic pontine glioma (DIPG) and two medulloblastoma cell lines (**Figure 2c**). B7-H3 was highly expressed by all four target cell lines (**Figure S2b**), with the highest expression observed in DIPG line HSJD-DIPG-007 (DIPG-007) and lowest expression in medulloblastoma line D425. VUMC-DIPG-10 (DIPG10) exhibited the broadest distribution of expression.

**Figure 2-.**
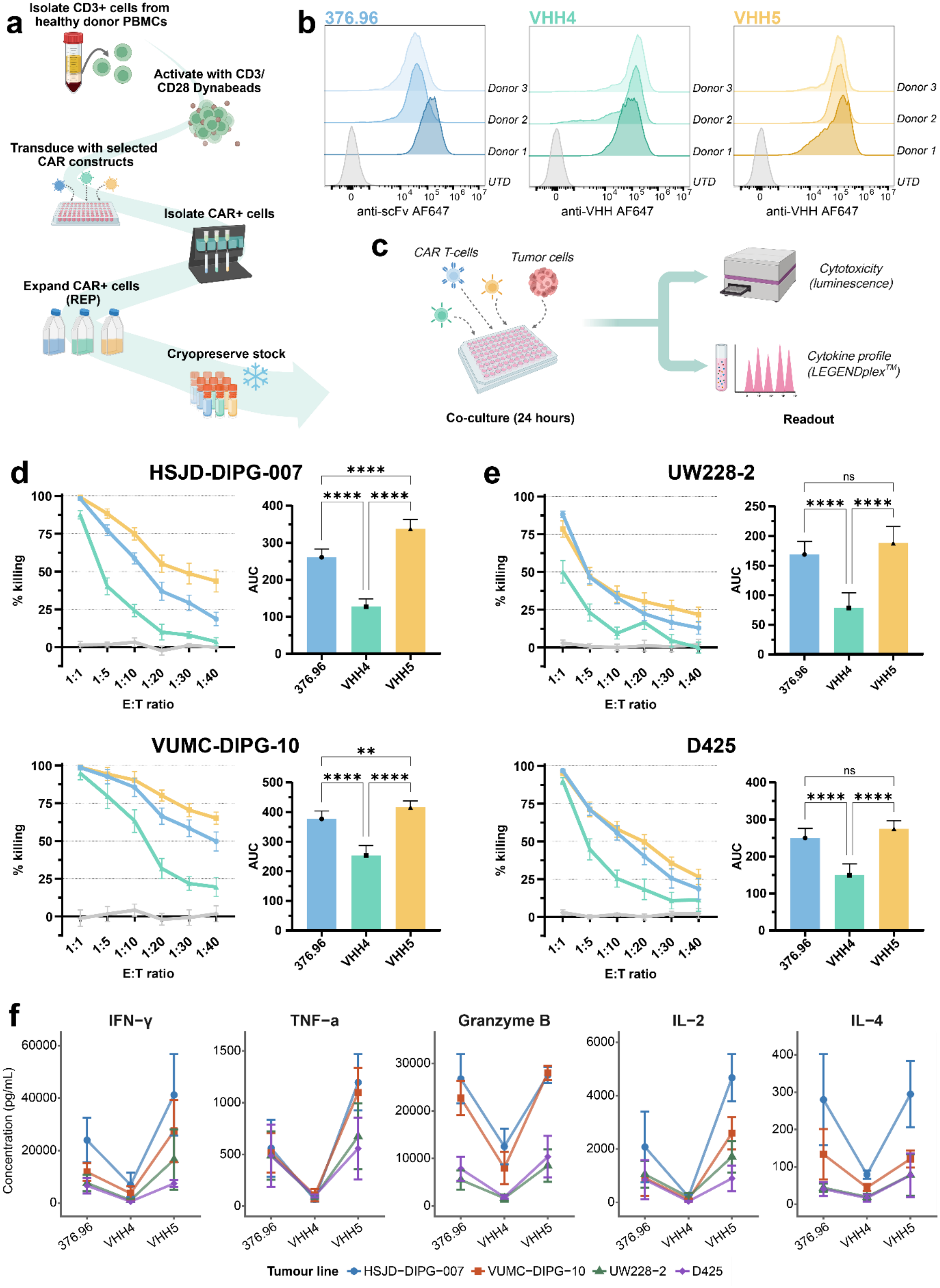
VHH-based B7-H3 CAR T-cells demonstrate potent cytotoxicity and effector cytokine secretion against pediatric CNS tumor lines. (a) Schematic overview of the experimental workflow for generation of CAR T-cells from human healthy donors. Created with BioRender.com. (b) Representative flow-cytometric histograms depicting expression of CAR on the surface of sorted transduced T-cells across three independent healthy donors. 376.96 CAR expression is measured with an anti-scFv antibody, VHH4 and VHH5 CAR expression with an anti-VHH antibody. (c) Experimental setup for 24-hour co-culture assays evaluating CAR T-cell cytotoxicity and secretome profiles against DIPG (d) and medulloblastoma (e) target tumor lines. (c) Created with BioRender.com. (d, e) Specific cytotoxicity of CAR T-cells co-cultured for 24 hours across a range of decreasing effector-to-target (E:T) ratios against (d) DIPG lines (HSJD-DIPG-007, top; VUMC-DIPG-10, bottom) and (e) medulloblastoma lines (UW228-2, top; D425, bottom). Target cell lysis (% killing) is shown as line graphs (left panels); area under the curve (AUC) quantifications are shown as bar graphs (right panels). Data is shown as mean ± SEM; n=3 donors. (d) All donors 1:1-1:10 E:T ratios n=4 independent experiments, 1:20-1:40 n=3 independent experiments; (e) UW228-2 donor 1 (D1) 1:1-1:10 n=7 independent experiments, 1:20-1:40 n=3 independent experiments, donor 2 (D2) and donor 3 (D3) n=3 independent experiments all ratios; D425 D1 n=4 independent experiments, D2 and D3 n=3 independent experiments all ratios. Statistical significance for AUC comparisons was determined using Welch’s ANOVA with Dunnett’s T3 post-hoc test. *p*<0.05 is considered significant; ns = not significant, ** *p*<0.01, **** *p*<0.0001. Untransduced = grey, 376.96 = blue, VHH4 = green, VHH5 = yellow. (f) Secretion concentration (pg/mL) of (left to right) IFN-γ, TNF-α, granzyme B, IL-2, and IL-4 measured in co-culture supernatants following 24-hour co-culture of CAR T-cells with DIPG and medulloblastoma cell lines at an E:T ratio of 1:5. Data is shown as mean of all experiments ± SEM, n = 3 donors; DIPG07 and VU494 D1 n=4 independent experiments, D2+D3 n=3 independent experiments, UW228-2 D1 n=5 independent experiments, D2+D3 n=3 independent experiments, D425 D1+D2 n=4 independent experiments, D3 n=3 independent experiments. HSJD-DIPG-007 = blue, circle; VUMC-DIPG-10 = red, square; UW228-2 = green, triangle; D425 = purple, diamond.

All three CAR T-cell products exerted potent cytotoxicity against the DIPG neurosphere lines, DIPG-007 and DIPG10, across a range of effector-to-target (E:T) ratios (**Figure 2d**), reaching 90-100% target lysis at an E:T ratio of 1:1. As E:T ratios decreased, functional differences became more pronounced. Cytotoxicity of VHH4 CAR T-cells declined rapidly, dropping to an average lysis of 3.6% against DIPG-007 and 19.5% against DIPG10 at an E:T ratio of 1:40. 376.96 and VHH5 CAR T-cells retained greater activity at low E:T ratios, with VHH5 CAR T-cells consistently outperforming 376.96 against both DIPG-007 (43.7% vs 18.7% target cell lysis, *p* < 0.01) and DIPG10 (65.1% vs 49.7% target cell lysis, *p* < 0.01) at an 1:40 E:T ratio. Area under the curve (AUC) analysis across E:T ratios confirmed that VHH5 CAR T-cells exerted significantly higher cumulative cytotoxicity against both DIPG lines compared to 376.96 (*p* < 0.0001 for DIPG-007; *p* < 0.01 for DIPG10).

A similar ranking of the three CAR T-cell products was observed against the medulloblastoma lines UW228-2 and D425, although overall cytotoxicity was lower than against DIPG lines (**Figure 2e**). In concordance with the DIPG data, VHH4 CAR-T cytotoxicity rapidly dropped as E:T ratios decreased (0% and 11.2% at 1:40 against UW228-2 and D425, respectively), resulting in a significantly lower AUC relative to VHH5 and 376.96 (*p* < 0.0001). Whilst overall AUC differences between VHH5 and 376.96 CAR-T were not statistically significant in medulloblastoma co-cultures, VHH5 CAR T-cells exhibited an overall trend towards enhanced cytotoxicity at lower E:T ratios against both lines. At 1:30, VHH5 CAR-T showed a significant increase in cytotoxicity against UW228-2 compared to 376.96 (*p* < 0.05,); at 1:20, VHH5 CAR-T showed a significant increase in cytotoxicity to 376.96 CAR-T against D425 (*p* < 0.05).

To further characterize CAR T-cell function, we quantified secreted cytokines and cytotoxic molecules following 24-hour co-culture. In line with the cytotoxicity data, VHH4 CAR T-cells produced the lowest concentration of effector molecules, including interferon-gamma (IFN-γ), tumor necrosis factor-alpha (TNF-α), granzyme B, interleukin (IL)-2, and IL-4 (**Figure 2f, Figure S2c-d**). In contrast, trends indicated VHH5 CAR T-cells produced higher levels of IFN-γ, TNF-α, and IL-2 than 376.96 CAR-T, most prominently in the DIPG cultures. These short-term functional assays demonstrate that VHH5 CAR T-cells either match or exceed the performance of the 376.96 benchmark CAR-T, with superior cytotoxicity and effector molecule release against DIPG tumor lines.

### VHH5 CAR T-cells show sustained function during repeated stimulation with tumor cells

To compare sustained antitumor activity of VHH5 and 376.96 CAR T-cells under repeated antigen exposure, we established a 21-day repetitive stimulation assay to compare the persistence of activity of VHH5 and 376.96 CAR T-cells, based on a protocol previously described by Zheng *et al.* (2026)^26^ (**Figure 3a**). CAR T-cells were seeded at an E:T ratio of 1:5, with fresh DIPG-007 cells added every 3-4 days. Live-cell fluorescence imaging was performed, with images acquired every 6 hours, and target cell viability was quantified based on green fluorescent signal intensity (**Figure 3b**). Across all three T-cell donors, VHH5 CAR-T demonstrated superior long-term tumor control compared to the 376.96 benchmark CAR-T, with enhanced persistence of cytotoxicity becoming evident in as early as the first round of restimulation in two of the three donors. AUC analysis showed lower cumulative tumor cell viability when exposed to VHH5 CAR-T across the 21-day assay, although this difference did not reach statistical significance (p = 0.12) (**Figure 3c, Figure S3a**).

**Figure 3.**
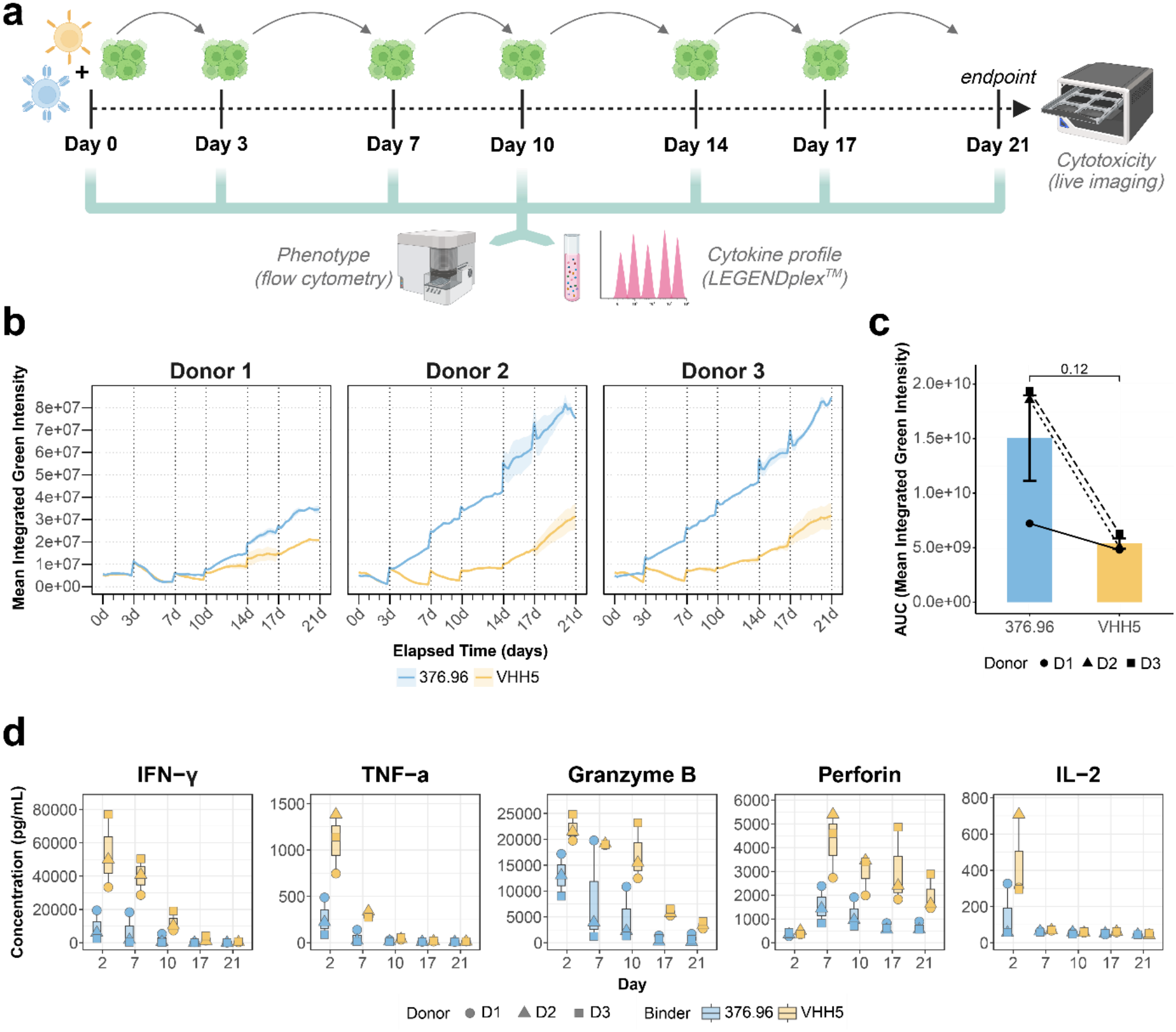
VHH5 CAR T-cells show robust cytotoxicity and effector molecule production following repetitive stimulation with HSJD-DIPG-007 cells. (a) Graphical representation of restimulation assay method. Cells seeded at day 0 in an E:T ratio of 1:5. (b) Viability of HSJD-DIPG-007 cells over 21 days, shown as mean integrated green intensity, after co-culture with 376.96 (blue) or VHH5 (yellow) CAR T-cells. Results from each T-cell donor are shown separately. Data collected (imaged) every 6 hours. Intensity values represent the mean of 4 images per well; data is shown as mean ± SEM (shading) across n=2 replicate wells. Vertical dotted line indicates restimulation timepoints. (c) AUC of mean integrated green intensity (viability) of HSJD-DIPG-007 cells after co-culture with 376.96 (blue) or VHH5 (yellow) CAR T-cells, across all restimulations. Data is shown as mean AUC ± SEM; n=3 donors. Donor 1 (D1) = circle; donor 2 (D2) = triangle; donor 3 (D3) = square. Statistical significance was determined by paired two-tailed t-test; *p*<0.05 is considered significant. (d) Concentration (pg/mL) of (left to right) IFN-γ, TNF-α, granzyme B, perforin, and IL-2 present in supernatants of co-culture, taken prior to restimulation. Data is shown as median and IQR; n=3 donors. 376.96 = blue; VHH5 = yellow; donor 1 (D1) = circle; donor 2 (D2) = triangle; donor 3 (D3) = square.

To investigate the cytokine and cytotoxic molecule secretion profile of the CAR T-cells, supernatants were collected from co-culture prior to each restimulation. VHH5 CAR T-cells showed higher overall concentrations of effector cytokines including IFN-γ, TNF-α, granzyme B, and IL-2 (**Figure 3d**). Most showed a peak at day 2 for both VHH5 and 376.96 CAR-T, likely reflective of initial activation and proliferation, and gradually declined over the course of the assay. Notably, VHH5 CAR T-cells showed more persistent cytokine production over the course of the assay and an overall more active cytokine profile (**Figure S3b**). In combination with the cytotoxicity data, this is consistent with sustained functional activity and repeated reactivation of VHH5 CAR T-cells.

To evaluate the phenotypic profile of CAR T-cells throughout prolonged restimulation with tumor cells, cell samples were collected prior to each restimulation and measured with spectral flow cytometry. Over the course of the assay, VHH5 CAR-T showed higher T-cell counts over time compared to 376.96 CAR T-cells (**Figure S4a**). To investigate the phenotypic hallmarks of each binder, all data across both VHH5 and 376.96 CAR-T across all time points were aggregated, and unsupervised clustering was performed on the CD8+ (**Figure 4a**) and CD4+ (**Figure S4b**) populations. Time was found to have a clear influence on clustering, as cells at day 0 clustered separately from other time points (**Figure S4c-d**). Furthermore, although both VHH5 and 376.96 CAR T-cells clustered together at day 0, segregation was observed on day 2 and became clearer as assay time increased.

**Figure 4.**
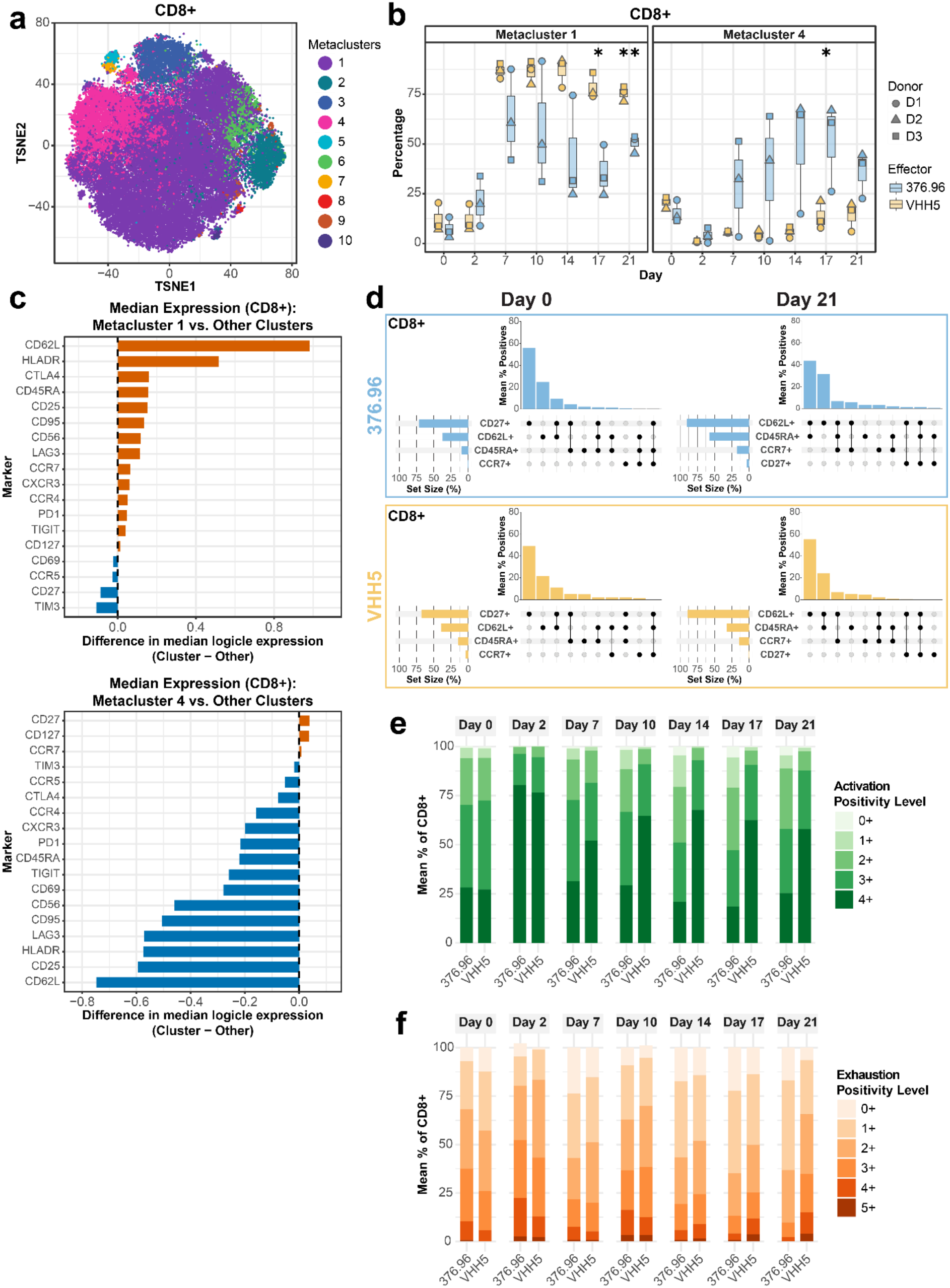
VHH5 CD8+ CAR T-cells exhibit a less differentiated, more activated phenotype following repeat tumor exposure. **(a)** t-Distributed Stochastic Neighbor Embedding (t-SNE) representation of the flow cytometry dataset showing clusters identified by FlowSOM and ConsensusClusterPlus meta-clustering. **(b)** Relative donor-averaged contribution (%) of 376.96 (blue) and VHH5 (yellow) CAR T-cells to key driving clusters, metacluster 1 (left) and metacluster 4 (right), across time points. Statistical significance was determined with an unpaired t-test on the logit-transformed percentages; not significant = *p*≥0.05 (not shown), * *p*<0.05, ** *p*<0.01. **(c)** Differential expression profiles of T-cell differentiation, activation, and exhaustion markers in cluster 1 (top) and cluster 4 (bottom). Differential expression was defined as the absolute difference between the logicle-transformed median of cells within the cluster versus the median of the median of all other clusters. **(d)** UpSet plots displaying the most abundant unique combinations of differentiation-associated markers on CD8+ 376.96 (blue, top) and VHH5 (yellow, bottom) CAR T-cells at day 0 (left) and day 21 (right). Combination frequencies were quantified per donor, averaged and scaled to 100%. n=3 donors. **(e)** Total positivity levels for activation-associated markers (CD25, CD56, CD69, HLA-DR) across all time points (left to right) on CD8+ cells. Values are quantified per donor, averaged and scaled to 100%. Degree of positivity is shown in green (low to high, light to dark). n=3 donors. **(f)** Total positivity levels for exhaustion-associated markers (CTLA-4, LAG3, TIGIT, TIM, PD-1) across all time points (left to right) on CD8+ cells. Values are quantified per donor, averaged and scaled to 100%. Degree of positivity is shown in orange (low to high, light to dark). n=3 donors.

For both CD8+ and CD4+ populations, two metaclusters showing the largest differences between binders and containing the highest abundance of events were identified as clusters of interest (**Figure S4e-f**). In the CD8+ population, metacluster 1 was mostly driven by VHH5 CAR-T, whilst 376.96 CAR-T were predominant in metacluster 4 (**Figure 4b**). Differential expression analysis of CD8+ metacluster 1 revealed an upregulation of most activation and exhaustion markers, as well as subset-associated markers; metacluster 4 demonstrated a downregulation of these markers (**Figure 4c**). In the CD4+ population, metacluster 4 was mostly driven by 376.96 CAR-T, and metacluster 6 by VHH5 CAR T-cells (**Figure S4g**). Consistent with the CD8+ data, the 376.96-abundant metacluster 4 revealed a higher level of downregulation across most markers, and VHH5-predominant metacluster 6 revealed upregulation of activation and subset markers, and downregulation of most exhaustion markers (**Figure S4h**). Overall, these results indicate a more activated phenotype for VHH5 compared to 376.96 CAR T-cells.

We assessed longitudinal changes in T-cell differentiation- and homing-associated markers CD45RA, CD27, CD62L, and CCR7. As CAR T-cell products had already undergone *ex vivo* activation and cytokine-driven expansion before repeated antigen stimulation, these cells would not necessarily follow canonical T-cell differentiation trajectories during this assay. Most CD8+ cells were single-positive for CD27 on day 0 (**Figure 4d**). By day 21, the predominant phenotype among 376.96 CAR T-cells was CD45RA+CD62L+ (43.8%), with an overall increase in CD45RA expression from 9.5% to 57.6%. This suggests substantial CD45RA re-expression during repeated antigen stimulation, potentially reflecting a shift towards a more differentiated effector-like state. In contrast, CD45RA expression increased less in VHH5 CAR T-cells, from 14.4% to 32.6%, with 24.3% of cells displaying the CD45RA+CD62L+ phenotype. The predominant VHH5 phenotype remained CD62L single-positive (55.2%). Similar changes were observed in CD4+ cells (**Figure S4i**). Overall, these findings suggest distinct differentiation-associated responses to repeated antigen stimulation, characterized by more pronounced CD45RA re-expression in 376.96 compared with VHH5 CAR T-cells, without establishing a definitive shift towards canonical TEMRA or central memory subsets.

To determine whether the phenotypes of these cells could be related back to the differential behavior of the two binders, we evaluated co-expression of either activation markers (CD25, CD56, CD69, and HLA-DR) or inhibitory/exhaustion-associated markers (CD95, CTLA-4, LAG3, TIGIT, TIM3, and PD-1) on CD8+ and CD4+ subsets. On day 0, 376.96 and VHH5 CAR-T showed comparable profiles, with only a slight increase in exhaustion marker co-expression by 376.96 CAR T-cells (**Figure 4e-f, Figure S4j-k**). Remarkably, VHH5 CAR T-cells showed the highest increase and retention of activation marker expression, with 57.9% of CD8+ cells expressing all 4 activation markers on day 21, compared to 25.3% of 376.96 CAR-T. This effect was more prominent in CD4+ cells, with co-expression of all 4 activation markers on 79.4% of VHH5 CAR-T, compared to 34.1% of 376.96 CAR T-cells. Overall, VHH5 CAR T-cells showed the highest proportion and magnitude of activation marker expression (**Figure S4l**), with an exhaustion marker profile that is relatively unchanged from day 0. In line with the cytotoxicity and secretome profile, these results support sustained reactivation of VHH5 CAR T-cells during repeated stimulation. Although 376.96 CAR T-cells do not highly upregulate exhaustion markers, they showed less evidence of reactivation than VHH5 CAR T-cells.

### Baseline metabolic profiles and CAR surface distribution

To investigate whether the functional differences between binders were reflected in baseline metabolism, oxygen consumption rate (OCR) and extracellular acidification rate (ECAR) were measured in the absence of antigen stimulation using the Seahorse XF T-cell Metabolic Profiling Assay (**Figure 5a)**. OCR and ECAR profiles were comparable between UTD, VHH4, VHH5, and 376.96 CAR T-cells (**Figure 5b, Figure S5a**) with no clear differences in basal or maximal respiration, spare respiratory capacity, proton leakage, or total ATP production, and substantial donor variation (**Figure S5b-f).** All T-cells derived a large proportion of their ATP from glycolysis rather than oxidative phosphorylation (OXPHOS) (**Figure S5g-h**), in line with an effector-skewed phenotype. Following aCD3/aCD28 stimulation (**Figure 5c**) metabolic responses were comparable between UTD and VHH CAR T-cells, with a non-significant trend towards lower response in 376.96 CAR T-cells (**Figure 5d and S5i**). Together, metabolic profiling at baseline and following CD3/CD28 stimulation did not reveal clear differences between VHH5 and 376.96 CAR T-cells that could account for their distinct functional responses during repeated tumor challenge.

**Figure 5-.**
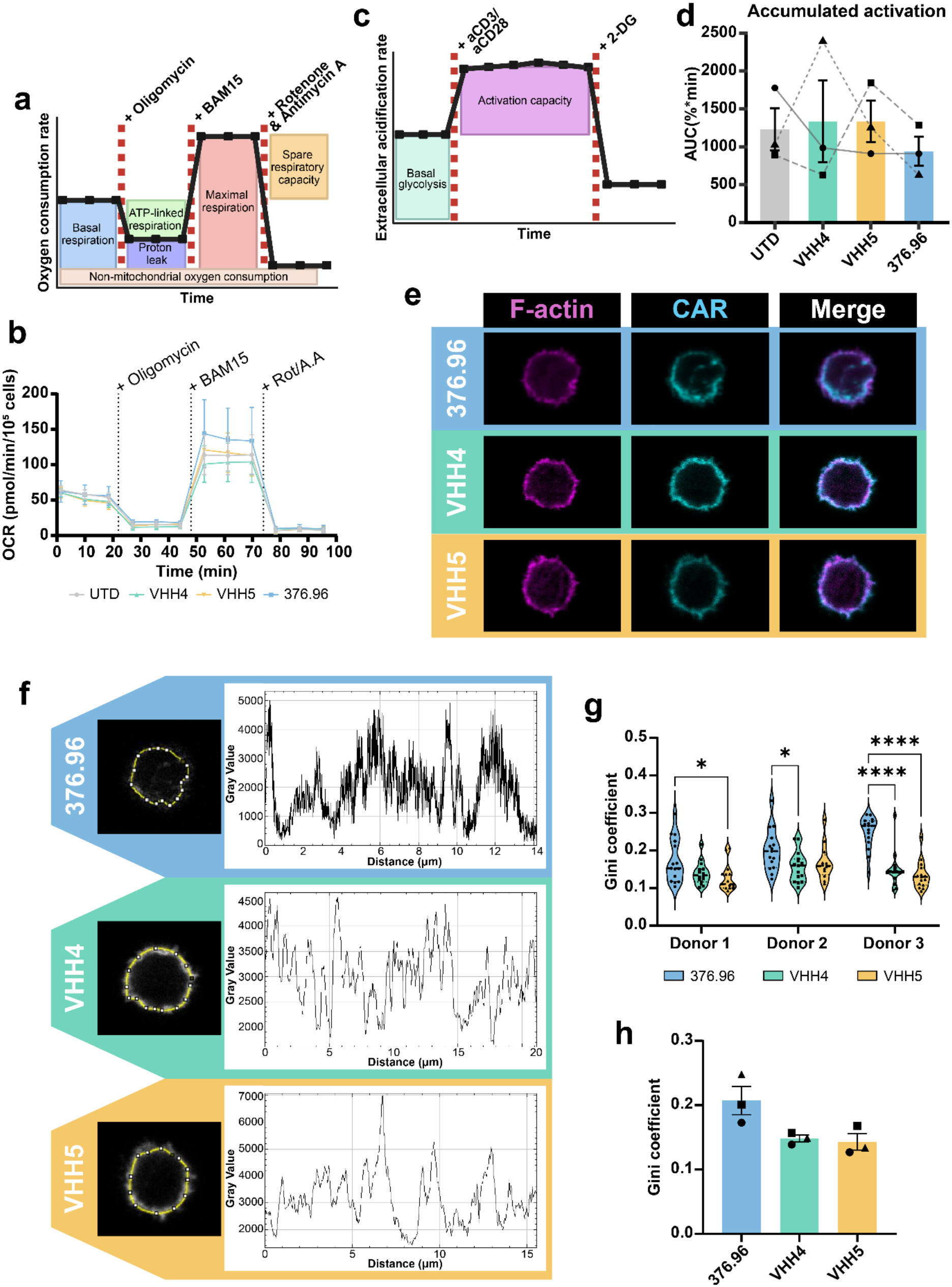
CAR-T cell undergo a glycolytic switch, with differential activation capacity and surface aggregation patterns. **(a)** Schematic representation of interpretation of bioenergetic profiling of T-cells. Adapted from Tang *et al.* (2026).^27^ Created with BioRender.com. **(b)** Metabolic profiling kinetics as measured during the Seahorse XF T-cell metabolic profiling assay, shown as oxygen consumption rate (OCR; pmol/min/10^5^ cells). Data is shown as the mean ± SEM of n=3 donors. **(c)** Schematic demonstrating determination of T-cell activation capacity, adapted from Tang *et al.* (2026).^27^ Created with BioRender.com. **(d)** Accumulated activation of T-cells post-stimulation, shown as AUC of the percentage increase from baseline over time. Data is shown as the mean ± SEM of n=3 donors. Statistical significance was tested with repeated measures one-way ANOVA with Greenhouse-Geisser correction, followed by Tukey’s post-hoc test. not significant *p*≥0.05 (not shown). **(e)** Representative images from (top to bottom) 376.96, VHH4, and VHH5 CAR T-cells. Membrane stain (F-actin, magenta), CAR (cyan), and merge of F-actin and CAR are shown (left to right). Images collected from donor 3. **(f)** Representative images (matched to cells visualized in e) showing the membrane tracing (left) and consequent gray value plots (right) used to measure variability in membrane CAR expression intensity. Gray value plots show the intensity profile in arbitrary units along the membrane (µm): peaks indicate relatively high expression intensity, valleys indicate relatively low expression intensity. Plots generated prior to background subtraction. **(g)** Violin plots showing distribution of CAR expression on the surface of 376.96, VHH4, and VHH5 CAR T-cells per donor. Statistical significance was determined using a mixed effects analysis followed by Tukey’s post-hoc test, analyzed individually per donor. not significant *p*≥0.05 (not shown), * *p*<0.05, **** *p*<0.0001. n=15 cells per construct and per donor, except VHH5 donor 2 (n=12 cells). 376.96 = blue, VHH4 = green, VHH5 = yellow, UTD = grey. Donor 1 = circle, donor 2 = triangle, donor 3 = square. **(h)** Bar graphs showing inequality of CAR expression patterns on the surface of CAR T-cells, quantified with the Gini coefficient. Data is shown as the mean ± SEM of n=3 donors, as the mean value per donor from n=15 cells (VHH5 donor 2 n=12 cells). Statistical significance was tested using a repeated measures one-way ANOVA with Geisser-Greenhouse correction, followed by Tukey’s post-hoc test; *p*<0.05 is significant, 376.96-VHH4 *p*=0.1763; 376.96-VHH5 *p*=0.2175; VHH4-VHH5 *p*=0.8116.

As scFv-based CARs contain an artificially linked VH–VL pair that can promote antigen-independent receptor aggregation, we also examined CAR surface distribution at baseline using confocal microscopy (**Figure 5e**). The degree of heterogeneity in CAR staining intensity along the cell membrane was quantified using the Gini coefficient (**Figure 5f**). 376.96 CAR-T cells consistently showed higher Gini coefficients than both VHH4 and VHH5 CAR T-cells across all three donors, with statistically significant differences between 376.96 and VHH5 in two of the three donors (**Figure 5g**). Although consistent in direction, these differences did not reach statistical significance when comparing means across three donors (*p* = 0.1783 and *p* = 0.2175 when comparing 376.96 to VHH4 and VHH5, respectively) (**Figure 5h**). Notably, VHH4 and VHH5 CAR T-cells showed similar Gini coefficients despite marked differences in cytotoxicity.

## Discussion

In this study, we tested whether CAR T-cell phenotype and fitness can be enhanced by utilizing VHH-based ABD. We systematically evaluated the potential of five B7-H3-directed VHH^23^ as ABD, benchmarked against the clinically relevant scFv clone 376.96^24,28^. We identified VHH5 as the most promising candidate, outperforming 376.96. Differences between the two binders were best revealed in short-term functional assays at low E:T ratios, and during repeated challenge assays over 21 days, where VHH5 CAR T-cells displayed a sustained function compared to 376.96 CAR-T. Notably, this advantage was not evident from the bioenergetic state of the cells at baseline. In contrast, differences in CAR surface distribution were already apparent in resting cells, with a more uneven distribution on 376.96 CAR T-cells than on VHH4 and VHH5 CAR T-cells.

CAR function is determined not only by the ABD itself but is closely tied to overall CAR structure. In particular, hinge length can affect antigen accessibility and therefore CAR activation, with the optimal configuration depending on the target and epitope.^9,29–32^ We found that hinge configuration substantially affected activation across binders, with the medium hinge supporting the strongest activation. Similarly, this study showed that favorable binding properties do not necessarily translate into optimal CAR T-cell function: VHH3 had the highest measured affinity but showed only moderate antigen-induced activation, whereas VHH4 performed well in the NFAT reporter assay but showed limited cytotoxicity in primary T-cells. VHH5, in contrast, performed consistently across both the initial screening and subsequent functional assays. And critically, differences between the lead VHH5 CAR and the established 376.96 scFv comparator became apparent only under more demanding functional conditions. These findings show the value of selecting VHH binders not just based on their binding properties but also based on functional performance within the CAR context.

We therefore compared VHH5 and 376.96 first at low E:T ratios and then during repeated tumor challenge to assess sustained function under repetitive stimulation. VHH5 already showed greater cytotoxicity than 376.96 at low E:T ratios, particularly against DIPG cells. During repeated challenge with DIPG-007 cells, this advantage extended beyond acute killing: across three donors, VHH5 CAR T-cells maintained tumor control, and continued to produce IFN-γ, TNF-α, granzyme B and IL-2, for longer than 376.96 CAR-T. Similarly, longitudinal phenotyping showed sustained expression of activation markers, consistent with maintained functional fitness. Together, these data show that the advantage of VHH5 becomes more apparent when CAR T-cell function is tested beyond short-term cytotoxicity alone and supports the use of prolonged functional assessment as part of CAR binder selection.

As all T-cells were expanded prior to testing, we did not expect the presence of a naïve population, which was confirmed by the baseline phenotype at the start of the restimulation assay. This was also reflected in the metabolic profile, where all T-cells, including UTD, derived a large proportion of their ATP from glycolysis. Glycolytic skewing of T-cells in the absence of exhaustion marker expression is indicative of a primed, effector phenotype.^33–40^ Beyond this shared effector-skewing, the baseline bioenergetic profile did not differ between constructs. Differences in basal and maximal respiration, spare respiratory capacity, and ATP production were small relative to the variation between donors. Notably, the metabolic signature that has been associated with tonic signaling^41^ – an elevated basal metabolic activity and reduced spare respiratory capacity accompanying an increased glycolytic dependence – was absent. We did observe a consistent trend of lower activation of 376.96 CAR T-cells in response to stimulation with aCD3/aCD28 compared to VHH5 CAR-T, in line with their reduced functional persistence during repeated tumor challenge.

We selected 376.96 as the scFv comparator due to its reported low propensity for tonic signaling among B7-H3-directed scFv CARs.^24^ Further, all constructs contain a 4-1BB co-stimulatory domain, which has been associated with improved persistence and reduced effects of tonic signaling.^32,42,43^ Nonetheless, we detected a more uneven CAR surface distribution on 376.96 CAR T-cells than on VHH4 and VHH5 CAR T-cells, consistent in direction across all three donors. Taken in combination with the attenuated functional persistence of these cells, our data suggests a reduced baseline fitness of 376.96 CAR T-cells leading to a reduction of long-term functionality, although not detectable by baseline bioenergetic profiling alone. This further highlights the importance of comprehensive profiling to gain insight into the true potential of CAR T-cells, beyond what can be captured by short-term functionality assays.

Comprehensive assessment of the safety profile of VHH5 is a critical next step prior to clinical translation. Although VHH-based CAR T-cells have been proven safe for clinical use, as demonstrated by cilta-cel,^13^ safety remains dependent on the properties of the individual binder. For example, Meeus *et al.* (2024) reported substantial toxicity of a B7-H3-targeting VHH CAR *in vivo*; however, the binder showed increased affinity for murine B7-H3, increasing the potential for on-target, off-tumor effects in these models.^11^ Furthermore, B7-H3 CAR T-cells incorporating ABDs with a range of affinities have already entered phase I clinical testing. Although VHH5 has a lower affinity than 376.96, the safety profile of this binder should be assessed directly, for example using tissue microarrays, before proceeding to early-phase clinical evaluation.

In summary, out of five B7-H3-directed VHH, systematic functional evaluation identified VHH5 as the lead CAR ABD. VHH5 CAR T-cells showed strong short-term cytotoxicity, particularly at low E:T ratios in DIPG models, as well as more sustained tumor control, effector molecule secretion, and activation during repeated tumor challenge than the 376.96 scFv benchmark. Baseline profiling showed that these functional differences were not accompanied by clear differences in bioenergetics, although we did observe a more uneven CAR surface distribution in the scFv-based construct. Together, these data support VHH5 as a candidate for further preclinical development. This study shows that selection of a CAR antigen binding domain cannot be based on binding affinity or short-term activation alone and support a function-first approach to CAR binder selection, in which prolonged functional performance is considered alongside conventional measures of affinity and acute activation.

## Materials and methods

### Nanobody library design

A novel library of VHH specific for B7-H3 was generated as previously described.^23^ In short, llamas were vaccinated with recombinant human 4Ig B7-H3 and murine 2Ig B7-H3 protein. After either one or two vaccination campaigns, RNA was isolated from peripheral blood mononuclear cells (PBMCs) collected from llamas, and VHH-encoding sequences were amplified to construct phage display libraries. Phage ELISA was used to identify 4Ig hB7-H3 specific VHH. VHH4 and VHH5 are characterized by Fang and Chalopin *et al.* (2026),^23^ identified as 621 and 636, respectively.

### Surface plasmon resonance (SPR) of VHH-Fc panel

The binding kinetics of the VHH-Fc fusions to 4Ig hB7-H3 was performed by SPR using a Biacore 1K system (Cytiva, Sweden) at an analysis temperature of 25°C using HBS-EP+ running buffer (10 mM HEPES, 150 mM NaCl, 3 mM EDTA, 0.05% v/v Surfactant P20, pH 7.4). AviTag-biotinylated 4Ig hB7-H3 protein was immobilized on a Series S Sensor Chip SA according to the manufacturer’s instructions. Six 1:2 serial dilutions of the selected VHH-Fcs (ranging from 0.625 nM to 20 nM) were injected at a flow rate of 30 µL/min with an association phase of 60 seconds, followed by a 300 second dissociation phase in running buffer. After each association–dissociation cycle, the sensor surface was regenerated by injecting 4M MgCl2 at 30 µL/min for 300 s. SPR data were acquired using Biacore 1K Insight Control Software (Cytiva, version 5.08.18.22405) and analyzed with Biacore 1K Insight Evaluation Software (Cytiva, version 5.08.18.22102). Kinetic parameters were determined by fitting the sensorgrams to a bivalent analyte binding model which describes the interaction as a two-step process: an initial 1:1 binding event characterized by the association rate constant (ka1, M⁻¹·s⁻¹) and dissociation rate constant (kd1, s⁻¹), followed by a second, avidity-driven binding event characterized by ka2 (RU⁻¹·s⁻¹) and kd2 (s⁻¹). The apparent equilibrium dissociation constant (KD, M) was calculated as kd1/ka1 to reflect the functional (avidity-corrected) affinity.

### Cell line culture

All cell lines were cultured under standard conditions (37°C, 5% CO_2_). Jurkat NFAT-GFP reporter cells were kindly provided by the Scheinberg lab (Memorial Sloan Kettering Cancer Center, New York, USA). Cells were cultured in RPMI + GlutaMAX™ (Gibco), supplemented with 10% fetal calf serum (FCS) (Sigma Aldrich) and 1% Penicillin/Streptomycin (P/S, Gibco).

Diffuse intrinsic pontine glioma cell lines VUMC-DIPG-10^44^ and HSJD-DIPG-007^45^, each containing a ZsGreen-luciferase construct, were kindly provided by the Hulleman group (Princess Máxima Center for Pediatric Oncology, Utrecht, the Netherlands). Cells were cultured in tumor stem medium (TSM), comprising 50% neurobasal-A medium (Gibco), 50% DMEM-F12 (Gibco), 1% 1M HEPES (Gibco), 1% 100X MEM-NEAA (Gibco), 1% 100X GlutaMAX (Gibco), 1% 100mM sodium pyruvate (Gibco) and 100ug/mL Primocin (InVivoGen) or 1% P/S, supplemented with 2% B-27 supplement without vitamin A (Gibco), 1% 100X N2 supplement (Gibco), 20ng/mL recombinant human FGF-basic (154 a.a., Peprotech), 20ng/mL recombinant human EGF (Peprotech), 10ng/mL recombinant human PDGF-AA (Peprotech), 10ng/mL recombinant human PDGF-BB (Peprotech), and 5IE/mL heparin sodium (StemCell Technologies). Cells were regularly checked and sorted for retained ZsGreen expression.

Medulloblastoma cell lines D425^46^ and UW228-2^47^ were kindly provided by the Kool group (Princess Máxima Center for Pediatric Oncology, Utrecht, the Netherlands). D425 and UW228-2 cells were cultured in high glucose DMEM with GlutaMAX™ and pyruvate (Gibco), supplemented with 10% FCS, 1% P/S, 2mM L-glutamine (Gibco), and 0.1mmol/L minimum essential medium non-essential amino acids (MEM-NEAA) (Gibco).

### Production of GFP-luciferase expressing cell lines

Cell lines D425 and UW228-2 were transduced with lentivirus containing a GFP-luciferase encoding construct (PCCL-CPPT-hPGK-GFPluc-bPRE4-SIN). Lentiviral production was performed as described below, after which cells were transduced at a multiplicity of infection (MOI) of 1. Approximately two weeks after transduction, GFP+ cells were sorted using a SH800S Sorter (Sony).

### Design and production of CAR constructs

All CAR constructs were designed in a second-generation CAR format, containing an ABD connected to an IgG1-based hinge, CD28 transmembrane domain, 4-1BB co-stimulatory domain, and CD3ζ signaling domain. The scFv fragment, derived from mAb clone 376.96^28^, was retrieved from patent US20190153063 (sequence ID 2) to serve as the ABD in the scFv benchmark constructs. Additional constructs contained one of each of the five novel VHH. Three different hinge lengths were tested, based on previously described IgG1 hinge sequences.^25^ The short hinge comprised the hinge domain only of IgG1, the medium hinge comprised the hinge and CH3 domain of IgG1, and the long hinge comprised a combination of hinge, CH2, and CH3 domains of IgG1, with mutations in the PELLGGG and ISR motifs. Sequence fragments were codon optimized using GenSmart codon optimization software and synthesized by GenScript (both GenScript Biotech). Each construct was cloned into the PCCL-CPPT-hPGK-bPRE4-SIN lentiviral transfer vector.^49^ Sequences were validated with whole plasmid sequencing (Macrogen Europe).

### Lentiviral vector production

Lentiviral particles were produced using standard calcium phosphate transfection (Takara Bio) of HEK-293T cells with the pMDL-g/pRRE, pMD2-VSVg, and pRSV-Rev plasmids.^50,51^ Virus was either collected and cryopreserved without concentration (Jurkat transductions), or concentrated by ultracentrifugation and resuspended in StemMACS (Miltenyi Biotech) + 1% P/S prior to cryopreservation (all other transductions). Transducing units per milliliter of concentrated vector batches were determined using serial dilution on Jurkat cells followed by flow cytometric analysis of CAR expression (VHH: MonoRab™ rabbit anti-camelid VHH cocktail PE (GenScript), scFv: anti-mouse IgG FITC (Sigma Aldrich)).

### Production of CAR+ Jurkat NFAT-GFP reporter cells

Lentiviral transduction was used to produce Jurkat NFAT-GFP reporter cells expressing each CAR construct. Lentivirus containing the CAR of interest was added to the Jurkat NFAT-GFP reporter cell line. Reporter cells not transduced with virus were kept as a negative control. Transduction efficiency was assessed with either PE-labelled human 4Ig B7-H3 protein (ACRO Biosystems) (all constructs) or MonoRab™ rabbit anti-camelid VHH cocktail (VHH constructs only). Cells were measured using a CytoFlex S flow cytometer (Beckmann Coulter).

### Plate-bound B7-H3 activation assay

To assess the activation capacity of each novel CAR construct in response to B7-H3 exposure, a plate-bound activation assay was used. EvenCoat Streptavadin-coated plates (R&D Systems) were coated with 25ng per well of biotinylated B7-H3 protein (4Ig, His, Avitag) (ACRO Biosystems). CAR+ Jurkat NFAT-GFP reporter cells were added to the plate at a density of 1*10^5^ cells per well in culture medium. Jurkat NFAT-GFP cells without CAR expression and cells cultured in medium only (no B7-H3 stimulation) were taken along as negative controls. Cells were incubated overnight under standard conditions (37°C, 5% CO_2_). After overnight incubation, plates were spun down and supernatant collected for further analysis. Cells were stained with 7-AAD (1:200, BioLegend) and measured using a Cytoflex S flow cytometer (Beckman Coulter). Activation was assessed based on GFP expression. Normalized MFI was calculated as:

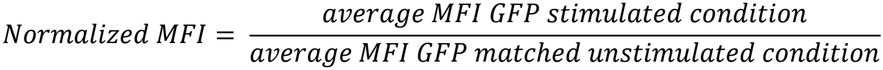

### Production of primary CAR T-cells

Peripheral blood (PB) was obtained from healthy donors in accordance with the Declaration of Helsinki, the collection protocol was approved by the ethical committee of the UMC Utrecht (METC 07-125/C). Peripheral blood mononuclear cells (PBMCs) were isolated using Ficoll-Paque Plus® (Cytiva). Human CD3 MicroBeads (Miltenyi) were used to isolate CD3+ T-cells, according to the manufacturer’s instructions.

Transduction of CD3+ T-cells was based on a previously established protocol.^49^ Briefly, CD3+ T-cells were activated for 3 days in cytotoxic T lymphocyte (CTL) medium (RPMI + Glutamax, 1% P/S, and 5% human serum), supplemented with 50IU/mL IL-2 (in-house pharmacy), 5ng/mL IL-7 and 5ng/mL IL-15 (both Miltenyi Biotech), plus aCD3/CD28 human dynabeads (Thermo Fisher Scientific) at a bead:cell ratio of 1:2.5. After 3 days, aCD3/CD28 dynabeads were removed and cells resuspended in StemMACS (Miltenyi Biotech) + 1% P/S, plus Lentiboost transduction enhancer (SIRION Biotech). Cells were transduced with lentivirus containing the CAR of interest at an MOI of 10. CD3+ T-cells exposed to the same culture conditions, but no virus (‘untransduced’), were included as a negative control. After overnight incubation under standard culture conditions (37°C, 5% CO_2_), remaining lentivirus was washed away and T-cells were resuspended in CTL medium supplemented with 50IU/mL IL-2, 5ng/mL IL-7, and 5ng/mL IL-15.

Transduction efficiency was assessed a minimum of 5 days post-transduction using flow cytometry. Cell viability was measured using ViaDye Red (Cytek Biosciences). Cells were stained for CD3 (PerCP, BioLegend), CD4 (VioBlue, Miltenyi Biotech), and CD8 (APC/Fire810, BioLegend) expression. CAR expression was confirmed with PE-labeled B7-H3 (4Ig) (ACRO Biosystems).

10 days after transduction, transduced cells were sorted using magnetic bead separation. Cells were stained with either PE-labelled human B7-H3 protein or MonoRab™ rabbit anti-camelid VHH cocktail, then incubated with anti-PE microbeads (Miltenyi Biotech) and sorted as per the manufacturer’s instructions.

After sorting, T-cells were expanded using a rapid expansion protocol (REP) adapted from Marcu-Malina *et al.* (2011).^52^ Briefly, 5×10^5^ to 1×10^6^ sorted T-cells were stimulated with an excess of irradiated feeder cells (12.5×106 pooled allogeneic PBMCs from ≥3 healthy donors (35 Gy), combined with 2.5×106 EBV-transformed allogeneic B-cells from three donors (80 Gy)) in 25 mL of CTL medium supplemented with 1 ug/mL PHA-L (ThermoFisher Scientific) and 50 U/mL IL-2 (in-house pharmacy). Media and IL-2 were refreshed twice weekly. After 10-14 days of expansion, cells were cryopreserved to be thawed for subsequent functional assays. T-cells were cultured in CTL medium supplemented with 50IU/mL IL-2, 5ng/mL IL-7, and 5ng/mL IL-15 upon thawing. Regular quality control checks were performed, whereby cells were stained with CD3 (PerCP, BioLegend), CD4 (VioBlue, Miltenyi Biotech), and CD8 (APC/Fire810, BioLegend) and CAR expression confirmed by staining cells with unconjugated MonoRab™ rabbit anti-scFv cocktail (376.96 CAR) or MonoRab™ rabbit anti-camelid VHH cocktail (VHH4 and VHH5) (both GenScript), followed by donkey anti-rabbit IgG AF647 (Invitrogen). Cells were measured using a CytoFlex S flow cytometer (Beckmann Coulter).

### 24-hour cytotoxicity assays

To assess the *in vitro* functionality of B7-H3 CAR T-cells, GFP-luciferase+ tumor cell lines were co-cultured with CAR T-cells. Growth curves were performed for all cell lines prior to co-culture experiments and used to inform seeding density. Cell lines were processed to a single cell suspension; MB lines were plated a maximum of 1 day in advance of co-culture, DIPG lines were plated 3 days in advance to facilitate sphere reformation. Tumor cells were seeded in their respective culture medium; CAR T-cells were prepared in CTL and added to tumor cells at indicated E:T ratios. Final volume was 50% tumor cell medium and 50% CTL. Cells were incubated for 24 hours under standard culture conditions (37°C, 5% CO_2_), after which supernatants were collected. To measure tumor cell viability,150µg/mL of d-Luciferin (PerkinElmer) was added to wells and incubated for 10 minutes at 37°C/5% CO_2_. Luminescence was measured using a FLUOstar Omega plate reader (BMG Labtech). Viability was calculated as:

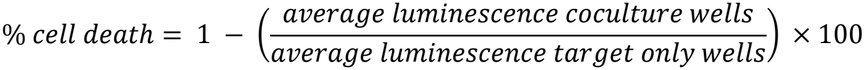

### Flow cytometry: B7-H3 expression on cell lines

To measure B7-H3 expression on the surface of each tumor cell line, equal numbers were collected from culture, washed in PBS, and stained with ViaDye^TM^ Red Fixable Viability Dye (Cytek Biosciences), B7-H3 RY586 (BD Biosciences), HLA-ABC PE-Cy7, and GD2 APC (both BioLegend). Cells were resuspended in FACS buffer (PBS + 1% FCS) and measured on a Cytek Aurora using the SpectroFlo software (both Cytek Biosciences, latter version 3.3.0). A matched unstained control was included for every condition. Data was unmixed with the SpectroFlo software (version 3.2.1) using single stains prepared on Cytek FSP CompBeads (Cytek Biosciences) with identical antibodies used for staining cells.

### Restimulation assay

To assess persistence, we designed a 21-day restimulation protocol, based on a protocol previously reported by Zheng *et al.* (2026)^26^. At day 0, CAR T-cells were seeded with HSJD-DIPG-007 cells at an E:T ratio of 1:5. Cells were imaged every 6 hours using the Incucyte® S3 (Sartorius; standard acquisition, 10X objective, brightfield and green channels). Duplicate plates were seeded and used to collect supernatants for secreted effector molecule analysis (see ‘*measuring cytokine and cytotoxic molecule production*’), and cells for flow cytometric analysis. Both were harvested prior to each restimulation. Every 3-4 days, the original number of tumor cells were reintroduced into the same culture, with a total of 5 restimulations. Measurements were ended at day 21. Tumor cell viability was calculated using the Incucyte Live-Cell Analysis Software (Sartorius), using the metric ‘Integrated Intensity’ (GCU x µm^2^) to measure green fluorescence per image (4 images per well, 2 replicate wells per condition).

Cells were phenotyped with a 25-color spectral flow cytometry panel. In short, cells were washed in PBS, then stained for 30 minutes at 4°C with ViaDye Red (Cytek Biosciences), followed by staining for 30 minutes at 4°C with extracellular marker antibodies (see Supplementary Methods, Table 1). Cells were resuspended in FACS buffer and measured on a Cytek Aurora using the SpectroFlo software. Pre-processing, gating, clustering, and statistical analysis methods applied to the data are outlined in the Supplementary Methods.

### Measuring cytokine and cytotoxic molecule production

To measure the cytokine and cytotoxic molecule production profile of CAR T-cells after co-culture with tumor cells (24-hour and restimulation assays), culture supernatants were measured with the LEGENDplex^TM^ Human CD8/NK Panel (BioLegend) as per the manufacturer’s instructions. Samples collected from 1:5 conditions of 24-hour killing assays were measured. For restimulation assay, fold change in cytokine production was calculated as:

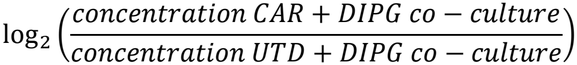

### Measuring T-cell metabolic profiles

#### Bioenergetic measurements

Oxygen consumption rates (OCR) and extracellular acidification rate (ECAR) were measured using the XFe24 Extracellular Flux Analyzer (Agilent Technologies) based on the manufacturer’s protocol. Based on previously reported methods,^27^ CAR T-cells were plated at a density of 1.5*10^5^ cells/well in Poly-D-Lysine (Gibco) pre-coated Seahorse XF24 V7 Cell Culture Microplates (Agilent Technologies) and centrifuged at 200× g for 3 minutes without break to let the cell attach. Plated cells were incubated in Seahorse XF RPMI medium (Agilent Technologies) with 2.0g/L glucose (Gibco), 1mM sodium pyruvate (Gibco), and 2mM L-Glutamine (Gibco) for 1 hour under 37°C in a non-CO_2_ incubator prior to the measurement. T Cell Metabolic Profiling Assay was performed based on the protocol provided by Agilent with Seahorse XFe24 FluxPak (Agilent Technologies). Basal respiration was defined as the average OCR values at baseline; ATP production-related oxygen consumption was defined as mitochondrial respiration changes detected after oligomycin (Sigma Aldrich) injection. Maximal respiration was defined as the highest OCR values after injection of BAM15 (MedChemExpress). Rotenone (MedChemExpress) and antimycin A (Sigma Aldrich) as complex I and III inhibitors were injected to shut down the entire electron transfer chain for non-mitochondrial oxygen consumption assessment. Proton leak was calculated as the OCR value difference between the oligomycin and rotenone/antimycin A injection. Nuclei were counterstained with Hoechst 33342 (Thermo Fisher) inside the Seahorse XFe24 Analyzer together with rotenone/antimycin A injection, visualized with a Leica Thunder Live Imager (Leica Microsystems) and counted using ImageJ v1.53o (NIH) for data normalization. Data analysis was performed on Wave Desktop 2.6.3 provided by Agilent.

#### T-cell activation capacity measurements

Proton efflux rate (PER) was calculated from ECAR measurements using the XF HS Mini Analyzer (Agilent Technologies) based on the manufacturer’s protocol. CAR-T cells were plated at a density of 7.5*10^4^ cells/well in Poly-D-Lysine (Gibco) pre-coated Seahorse XFp Cell Culture Miniplates (Agilent Technologies) and centrifuged at 200× g for 3 minutes without break to let the cell attach. Plated cells were incubated in Seahorse XF RPMI medium (Agilent Technologies) with 2.0g/L glucose (Gibco), 1mM sodium pyruvate (Gibco), and 2mM L-Glutamine (Gibco) for 1 hour under 37°C in a non-CO_2_ incubator prior to the measurement. Human T Cell Activation Test was performed based on the protocol provided by Agilent with Seahorse XFp FluxPak (Agilent Technologies). Basal T-cell activity was defined as the average PER values at baseline before activation; PER changes were defined as T cell activation kinetics after ImmunoCult™ Human CD3/CD28 T Cell Activator (STEMCELL Technologies) injection. 2-Deoxy-D-Glucose (Sigma Aldrich) was introduced to shut down all glycolytic-related proton efflux. Nuclei were counterstained with Hoechst 33342 (Thermo Fisher) inside the Seahorse XF HS Mini Analyzer together with 2-DG injection, visualized with a Leica Thunder Live Imager (Leica Microsystem) and counted using ImageJ v1.53o (NIH) for data normalization. Data analysis was performed on the Seahorse Analytics Platform provided by Agilent.

### Visualization of CAR surface expression patterns

#### Immunofluorescence staining

Confocal microscopy was used to visualize CAR surface expression patterns. Glass coverslips (13mm, VWR) were coated with poly-D-lysine (Gibco) for 1 hour under standard culture conditions (37°C, 5% CO_2_). After coating, 5*10^5^ cells were incubated on the coverslips for 1 hour and subsequently fixed using 4% paraformaldehyde (Electron Microscopy Sciences) in PBS for 10 minutes at room temperature. Cells were blocked with blocking buffer (3% bovine serum albumin in PBS) and incubated with unconjugated MonoRab™ rabbit anti-scFv cocktail (376.96 CAR) or MonoRab™ rabbit anti-camelid VHH cocktail (VHH4 and VHH5 CAR), followed by donkey anti-rabbit IgG AF647 and F-phalloidin-STAR 460L (Abberior) for 1 hour at room temperature. After staining, cells were washed with PBS containing NucSpot Live 488 (Biotium). Coverslips were mounted on glass microscopy slides (ground 45°, Epredia) using ProLong Glass Antifade Mountant (Invitrogen) and left to dry overnight at room temperature. Cells were kept protected from light throughout. Slides were stored at 4°C until imaging.

#### Confocal fluorescence imaging

Slides were imaged using a STELLARIS confocal microscope (Leica Microsystems) with a 63x/1.40 oil objective. Cells were excited with a 485nm laser. Nuclear and membrane stain signals (NucSpot Live 488 and F-phalloidin-STAR 460L) were collected within the spectral windows of 500-564nm and 600-829nm, respectively. For AF647 signal collection, cells were excited in a separate sequence with the 586nm laser and collected in the 600-829nm spectral window. Representative images for each condition were analyzed in Leica Application Suite X software (version 3.11.2, Leica Microsystems).

#### Image processing

To quantify the spatial distribution of CAR following surface staining, fluorescence on the membrane of cells was manually traced using FIJI (ImageJ, version 1.53o, NIH) with the segmented line tool (width 5 pixels). Gray values along the segmented line were exported per cell and background signal subtracted per image. The Gini coefficient was used to quantify (in)equality in CAR staining intensity along the cell membrane.^53^ Briefly, the Gini coefficient describes the inequality of a population, where 0 indicates complete equality (all pixels have equal intensity) and 1 indicates complete inequality (all signal is restricted to one pixel). The Gini coefficient was calculated from the intensity distribution using the ineq package in R.

### Data visualization and statistical analysis

Flow cytometry data were analyzed with FlowJo^TM^ software (v10.10.0.0, BD Biosciences). Data were visualized and statistical analysis performed with either GraphPad Prism (version 11.0.02, GraphPad Software, Boston, Massachusetts USA) or R (version 4.6.1, 2026^54^). Claude Sonnet 5 was used to assist in the generation and debugging of code in R, and to guide some statistical analysis. Data are presented as mean ± SEM, unless otherwise stated. Normality was assumed unless otherwise stated. The specific test, sample size, and any corrections are stated in the corresponding figure legends. Results were considered statistically significant when *p* < 0.05.

## Acknowledgements

The authors wish to thank Claudia Rössig and Ramona Meissner (University Children’s Hospital Muenster and Princess Máxima Center for Pediatric Oncology) for providing gene sequences for the IgG hinge domains used in the CAR constructs. We are also grateful to the research groups of David Scheinberg (Memorial Sloan Kettering Cancer Center) for providing the Jurkat NFAT-GFP reporter cell line, as well as the Esther Hulleman and Marcel Kool (Princess Máxima Center for Pediatric Oncology / Hopp Children’s Cancer Center Heidelberg) for providing the DIPG and medulloblastoma cell lines, respectively.

Additionally, we thank the Flow Cytometry Facility at the Princess Máxima Center for Pediatric Oncology, in particular Jeroen van Velzen and Naoual Chadhi. This research was supported by the Princess Máxima Center Foundation.

## Author contributions

C.v.d.P, A.M.C., S.N., and F.C. wrote and edited the manuscript. C.Y.J. and B.C. provided the VHH binders, C.v.d.P., V.K., Y.L., J.E., M.v.H., B.C., and K.S. performed experiments. C.v.d.P., N.M.M.D, B.C., and Z.T. analyzed the data. W.V., C.Y.J., E.W.H., and J.v.d.L. reviewed the manuscript. A.M.C., S.N., and F.C. co-supervised the project. All authors read and approved the final manuscript.

## Abbreviations

ABD: antigen binding domain
ATP: adenosine triphosphate
AUC: area under the curve
B7-H3: B7 homolog
3CAR: chimeric antigen receptor
CNS: central nervous system
DIPG: diffuse intrinsic pontine glioma
IFN: interferon
IL: interleukin
IQR: interquartile range
MFI: median fluorescence intensity
OXPHOS: oxidative phosphorylation
REP: rapid expansion protocol
scFv: single-chain variable fragment antibody
TEMRA: terminally differentiated effector cell re-expressing CD45RA
TNF: tumor necrosis factor
UTD: untransduced
VHH: single domain antibody, variable heavy domain of a heavy-chain antibody

