## Supplementary Material for "A novel VHH-based B7-H3 CAR T-cell enhances long-term functional durability"

#### Supplementary Methods

##### Restimulation assay phenotyping panel

**Table 1: Spectral flow cytometry panel used for restimulation assay.**

| Marker | Fluorochrome | Clone | Manufacturer |
| --- | --- | --- | --- |
| CD45RA | BUV395 | HI100 | BD BioSciences |
| CD3 | BUV496 | UCHT1 | BD BioSciences |
| γδ TCR | BUV661 | 11F2 | BD BioSciences |
| CD4 | BUV805 | RPA-T4 | BD BioSciences |
| CD62L | BV480 | SK11 | BD BioSciences |
| CCR5 | BUV737 | 3A9 | BD BioSciences |
| TIGIT | BB700 | 741182 | BD BioSciences |
| CD25 | BV605 | BC96 | BioLegend |
| HLA-DR | BV570 | L243 | BioLegend |
| CD95 | BV711 | DX2 | BioLegend |
| PD-1 | BV750 | EH12.2H7 | BioLegend |
| CXCR3 | BV785 | G025H7 | BioLegend |
| CCR7 | PE-Dazzle 594 | G043H7 | BioLegend |
| CD69 | PE-Fire 640 | FN50 | BioLegend |
| TIM-3 | PE-Cy5 | F38-2E2 | BioLegend |
| CD45 | PE-Fire 700 | HI30 | BioLegend |
| LAG-3 | PE-Cy7 | 11C3C65 | BioLegend |
| CCR4 | PE-Fire 810 | L291H4 | BioLegend |
| CD56 | APC-Fire 750 | QA17A16 | BioLegend |
| CD8 | APC-Fire 810 | SK1 | BioLegend |
| CD27 | Spark NIR 685 | O323 | BioLegend |
| CTLA-4 | PerCP-eFluor 710 | 14D3 | Thermo Fisher Scientific |
| CD127 | cFluor R720 | A019D5 | Cytek Biosciences |
| Human 4Ig B7-H3 protein | PE | n/a | ACRO Biosystems |

##### Processing pipeline of spectral flow dataset

###### *Sample pre-processing, QC, and transformation*

Raw spectral flow cytometry data were unmixed in SpectroFlo using lot-matched single-stain reference controls, followed by minor manual adjustments to unmixing matrices. Unmixed FCS files were imported into R using flowCore (v2.24.0). Fluorescent channels were logicle-transformed (estimateLogicle, from flowWorkspace v4.24.0), and scatter parameters (FSC/SSC) were linearly transformed to maintain consistent dynamic range across samples and channels. Signal artifacts and anomalous events were removed by filtering out events exceeding upper detector limits, followed by automated quality control using PeacoQC (v 1.22.0, default settings). Debris, doublets, and dead cells were manually excluded in FlowJo (v10.10, BD Biosciences).

###### *Gating hierarchy and population extraction*

Target cell populations were identified by manual hierarchical gating in FlowJo. The resulting FlowJo workspace was parsed into R using CytoML (v2.24.0) and flowWorkspace to extract population frequencies, absolute cell counts, and median fluorescence intensities (MFIs). Single-cell events corresponding to live CD4+ and CD8+ T-cell subsets were exported as distinct FCS files for downstream unsupervised analysis.

###### *High-dimensional clustering and metaclustering*

For CD4+ and CD8+ T-cell populations separately, FCS files were aggregated and downsampled to a total of 200,000 cells, distributed evenly across timepoint and effector combinations. Unsupervised clustering was performed on the aggregated datasets using the FlowSOM package (v2.20.0) with a $10 \times 10$ self-organizing map (SOM) grid structure ($20$ training iterations, rlen = 20) based on the surface expression of CD45RA, CD62L, CD25, CD95, PD-1, CXCR3, CTLA-4, CCR7, CD69, TIM-3, LAG-3, CD127, CD56, CCR4, CCR5, HLA-DR, CD27, and TIGIT. The full dataset was subsequently mapped onto this FlowSOM model using the NewData() function.

The 100 resulting SOM nodes were metaclustered into 10 distinct metaclusters based on node MFI profiles across all aforementioned markers using ConsensusClusterPlus (v1.76.0), employing Euclidean distance metrics and hierarchical clustering algorithms. For each individual sample, relative metacluster abundances were calculated and resulting percentages were compared between effector types. Statistical comparisons of metacluster proportions were performed on logit-transformed percentages ($\text{logit}(p) = \log(p/(1-p)))$) using Student's $t$-test implemented via ggpubr (v1.0.0).

##### *Single-cell marker profiling and statistical analysis*

In addition to unsupervised clustering, single-cell positivity for activation markers (CD25, CD69, HLA-DR, CD56) and exhaustion markers (CTLA-4, TIM-3, LAG-3, PD-1, TIGIT) was evaluated based on gating thresholds established in the manual hierarchy. Positivity levels for these individual markers and multi-marker combinations were calculated at the single-cell level, and relative frequencies were compared across timepoints and effector groups.

#### Metabolic profile: equations for absolute ATP production rate calculation

Absolute ATP production rate was calculated with the following equations listed below.

Mitochondrial ATP production rate

Equation 1. $\text{ATP-OCR} = \text{OCR}^{\text{Basal}} - \text{OCR}^{\text{Oligomycin}}$

Equation 2. $\text{MitoATP} = \text{ATP-OCR} \times 2\ (\text{pmol O/pmol O}_2) \times \text{P/O}\ (\text{pmol ATP/pmol O})$

Glycolytic ATP production rate

Equation 3. $\text{MitoOCR} = \text{OCR}^{\text{Basal}} - \text{OCR}^{\text{Rotenone/Antimycin A}}$

Equation 4. $\text{MitoPER} = \text{MitoOCR} \times \text{CCF}\ (\text{pmol H}^+\text{/pmol O}_2)$

Equation 5. $\text{PER} = \text{ECAR} \times \text{BF} \times \text{Vol} \times \text{Kvol}$

Equation 6. $\text{GlycoPER} = \text{PER} - \text{MitoPER}$

Equation 7. $\text{Glucose} + 2\ \text{ADP} + 2\ \text{Pi} \rightarrow 2\ \text{Lactate} + \textbf{2 ATP} + 2\ \text{H}_2\text{O} + \textbf{2 H}^{\boldsymbol{+}}$

Equation 8. $\text{GlycoATP} = \text{GlycoPER}$

**OCR**: oxygen consumption rate; **P/O**: stoichiometry of ATP phosphorylated per atoms of oxygen reduced (constant value: 2.75); **PER**: proton efflux rate; **CCF**: $CO_2$ contribution factor (constant value: 0.6) for Seahorse XFe24 Cell Analyzer; **BF**: buffer factor (constant value: 2.6) for XF RPMI Assay medium; **Vol**: XF microchamber volume (constant value: 5.65µl) for XF V7 cell plate; **Kvol**: volumetric scaling factor (constant value: 1.19) for Seahorse XFe24 Cell Analyzer.

### Supplementary figures

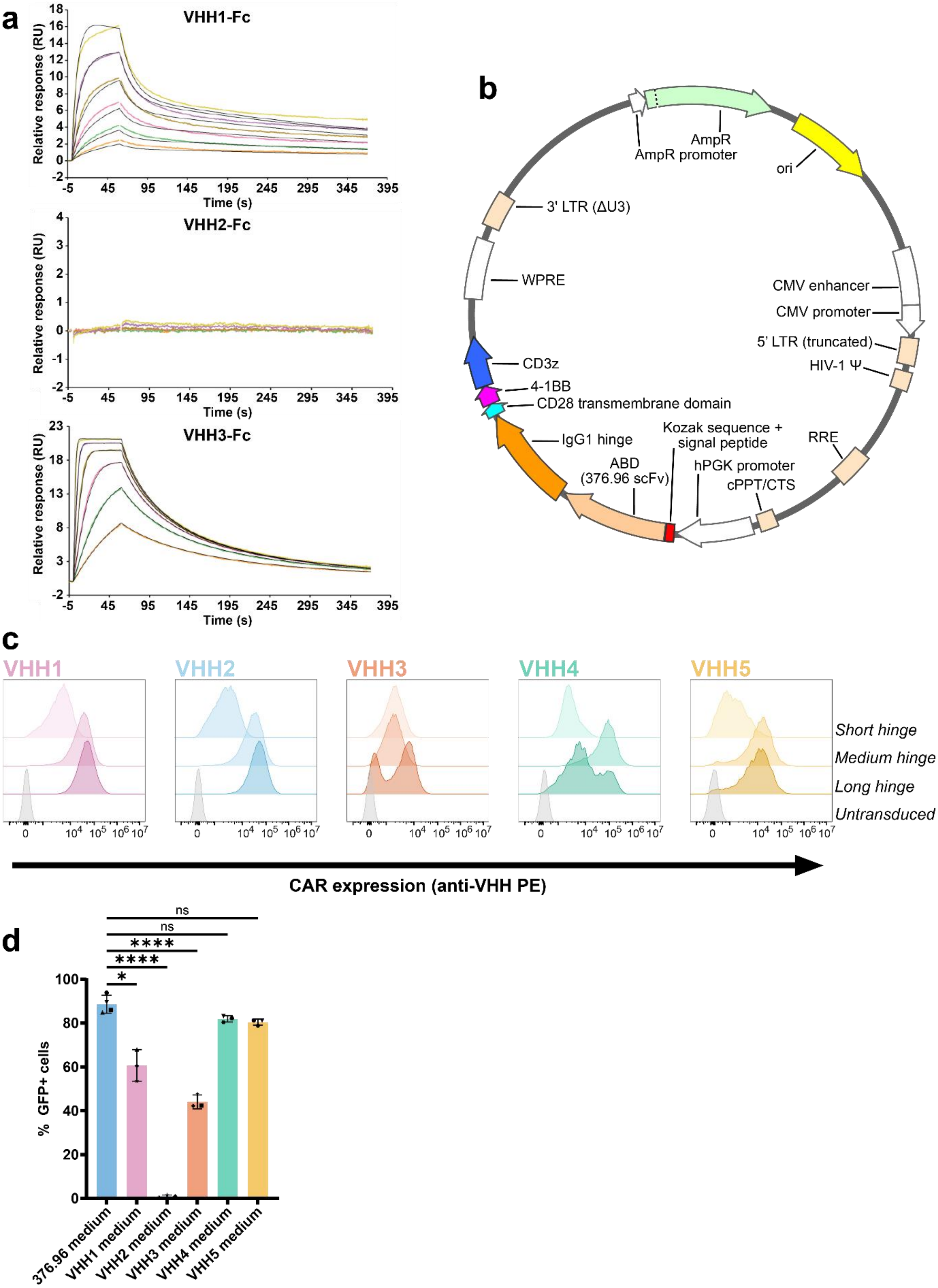

a
VHH1-Fc
Relative response (RU)
18 16 14 12 10 8 6 4 2 0 -2
-5 45 95 145 195 245 295 345 395
Time (s)
VHH2-Fc
Relative response (RU)
4 3 2 1 0 -1 -2
-5 45 95 145 195 245 295 345 395
Time (s)
VHH3-Fc
Relative response (RU)
23 18 13 8 3 -2
-5 45 95 145 195 245 295 345 395
Time (s)
b
AmpR promoter
AmpR
ori
CMV enhancer
CMV promoter
5’ LTR (truncated)
HIV-1 Ψ
RRE
cPPT/CTS
hPGK promoter
Kozak sequence + signal peptide
ABD (376.96 scFv)
IgG1 hinge
CD28 transmembrane domain
4-1BB
CD3z
WPRE
3' LTR (ΔU3)
c
VHH1
0 $10^4$ $10^5$ $10^6$ $10^7$
VHH2
0 $10^4$ $10^5$ $10^6$ $10^7$
VHH3
0 $10^4$ $10^5$ $10^6$ $10^7$
VHH4
0 $10^4$ $10^5$ $10^6$ $10^7$
VHH5
0 $10^4$ $10^5$ $10^6$ $10^7$
Short hinge
Medium hinge
Long hinge
Untransduced
CAR expression (anti-VHH PE)
d
ns
ns
****
****
*
% GFP+ cells
100 80 60 40 20 0
376.96 medium
VHH1 medium
VHH2 medium
VHH3 medium
VHH4 medium
VHH5 medium

**Figure S1. Characterization of structure, binding kinetics, and functional activation in Jurkat NFAT-GFP reporter cells of novel B7-H3-directed VHH. (a)** Surface plasmon resonance (SPR) sensorgrams displaying real-time binding kinetics of bivalent VHH-Fc fusion proteins (VHH1-Fc, VHH2-Fc, and VHH3-Fc) interacting with immobilized 4Ig human B7-H3 (hB7H3). Serial two-fold dilutions of VHH-Fc constructs ranged from 0.625 to 20 nM (orange: 0.625 nM, green: 1.25 nM, pink: 2.5 nM, brown: 5 nM, purple: 10 nM, yellow: 20 nM). Sensorgrams shown are representative of three independent experiments. **(b)** Representative plasmid map of the lentiviral transfer vector encoding the second-generation B7-H3 CAR construct, with key features highlighted. The map of the 376.96 scFv clone (with long hinge) is shown. **(c)** Flow cytometry histograms of cell-surface CAR expression on Jurkat NFAT-GFP reporter lines transduced with short, medium, or long hinge variants across all tested binders (shaded from light to dark). Surface expression of the 376.96 scFv benchmark was detected using an anti-scFv antibody, whereas VHH constructs were detected using an anti-VHH antibody. Untransduced Jurkat NFAT-GFP reporter cells served as negative controls, unstained VHH4-short used for VHH4 negative control. **(d)** Percentage of GFP+ Jurkat NFAT-GFP reporter cells expressing medium hinge CAR constructs following overnight stimulation with plate-bound recombinant B7-H3. Data are shown as mean ± SEM; individual datapoints indicate independent experiments (n = 4 376.96 construct, n = 3 all VHH constructs). Statistical significance relative to the 376.96 scFv control was determined using Welch’s ANOVA with Dunnett’s T3 post-hoc test; ns = not significant ($p \geq 0.05$), * $p < 0.05$, **** $p < 0.0001$. 376.96 (dark blue), VHH1 (pink), VHH2 (light blue), VHH3 (orange), VHH4 (green), VHH5 (yellow).

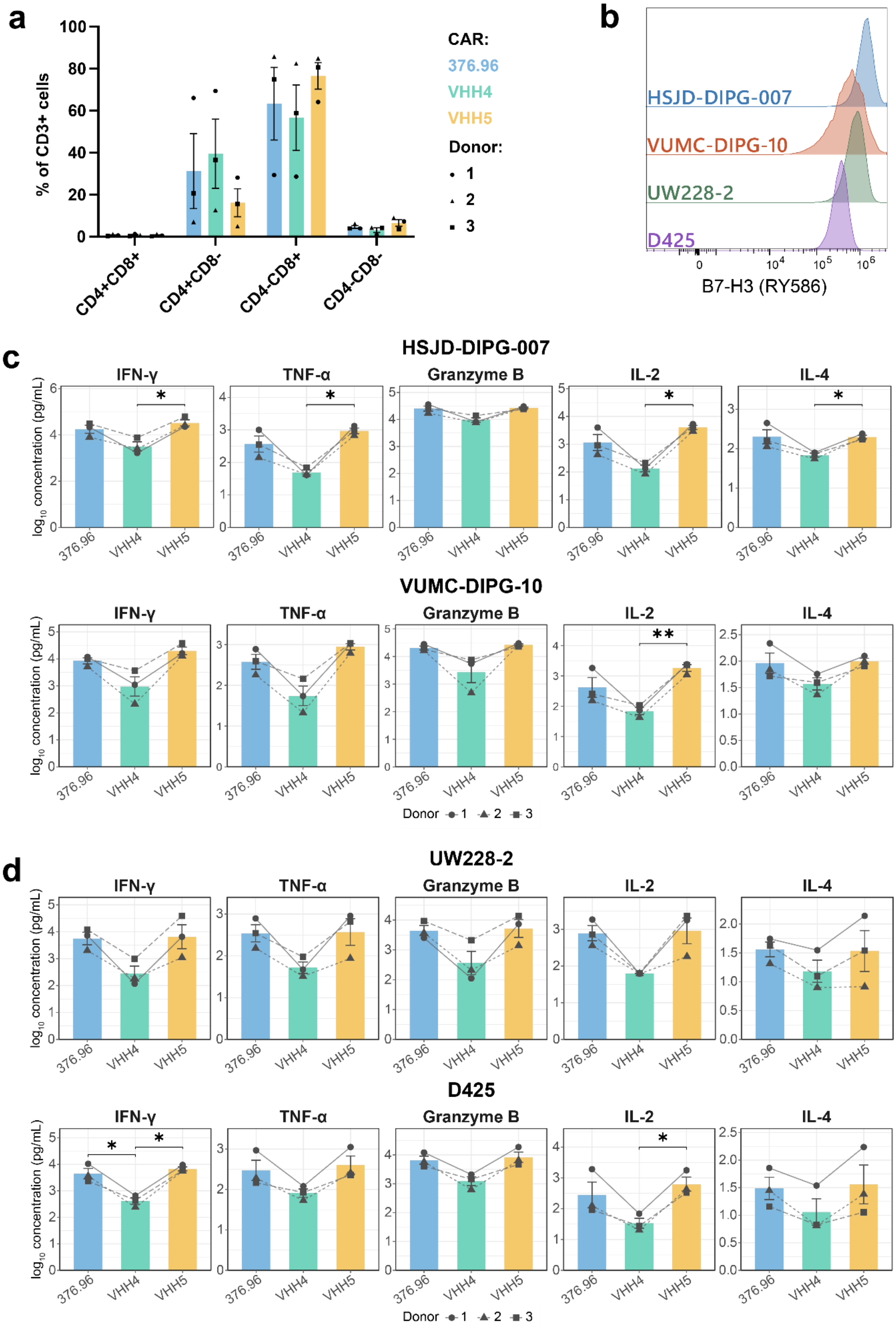

a
% of CD3+ cells
100
80
60
40
20
0
CD4+CD8+
CD4+CD8-
CD4-CD8+
CD4-CD8-
CAR:
376.96
VHH4
VHH5
Donor:
1
2
3
b
HSJD-DIPG-007
VUMC-DIPG-10
UW228-2
D425
0 $10^4$ $10^5$ $10^6$
B7-H3 (RY586)
c
HSJD-DIPG-007
$\log_{10}$ concentration (pg/mL)
IFN-γ
0 2 4 6
*
376.96 VHH4 VHH5
TNF-α
0 1 2 3 4
*
376.96 VHH4 VHH5
Granzyme B
0 1 2 3 4 5
376.96 VHH4 VHH5
IL-2
0 1 2 3 4 5
*
376.96 VHH4 VHH5
IL-4
0 1 2 3
*
376.96 VHH4 VHH5
VUMC-DIPG-10
$\log_{10}$ concentration (pg/mL)
IFN-γ
0 1 2 3 4 5
376.96 VHH4 VHH5
TNF-α
0 1 2 3
376.96 VHH4 VHH5
Granzyme B
0 1 2 3 4 5
376.96 VHH4 VHH5
IL-2
0 1 2 3 4
**
376.96 VHH4 VHH5
IL-4
0.0 0.5 1.0 1.5 2.0 2.5
376.96 VHH4 VHH5
Donor 1 2 3
d
UW228-2
$\log_{10}$ concentration (pg/mL)
IFN-γ
0 1 2 3 4 5
376.96 VHH4 VHH5
TNF-α
0 1 2 3
376.96 VHH4 VHH5
Granzyme B
0 1 2 3 4
376.96 VHH4 VHH5
IL-2
0 1 2 3
376.96 VHH4 VHH5
IL-4
0.0 0.5 1.0 1.5 2.0
376.96 VHH4 VHH5
D425
$\log_{10}$ concentration (pg/mL)
IFN-γ
0 1 2 3 4 5
* *
376.96 VHH4 VHH5
TNF-α
0 1 2 3
376.96 VHH4 VHH5
Granzyme B
0 1 2 3 4
376.96 VHH4 VHH5
IL-2
0 1 2 3 4
*
376.96 VHH4 VHH5
IL-4
0.0 0.5 1.0 1.5 2.0 2.5
376.96 VHH4 VHH5
Donor 1 2 3

**Figure S2. Phenotypic composition of B7-H3 CAR T-cells and cytokine secretion profiles following co-culture with DIPG and medulloblastoma cell lines. (a)** CD4 and CD8 subset distribution across transduced CAR T-cell populations, shown as percentage of CD3+ cells (n = 3 donors). 376.96 CAR (blue), VHH4 CAR (green), VHH5 CAR (yellow); donor 1 (circle), donor 2 (triangle), donor 3 (square). **(b)** Flow cytometry histograms depicting surface B7-H3 expression across pediatric CNS tumor lines HSJD-DIPG-007 (blue), VUMC-DIPG-10 (red), UW228-2 (green), and D425 (purple). **(c), (d)** Secretion of IFN-γ, TNF-α, granzyme B, IL-2, and IL-4 (log10 concentration, pg/mL) measured in supernatants following 24-hour co-culture of T-cells at an E:T ratio of 1:5 with **(c)** DIPG lines HSJD-DIPG-007 (top) and VUMC-DIPG-10 (bottom), and **(d)** medulloblastoma lines UW228-2 (top) and D425 (bottom). Statistical testing was performed on log10 transformed donor means using repeated measures ANOVA followed by paired t-tests with Holm correction for multiple comparisons. Not significant (not shown) $p \geq 0.05$, * $p < 0.05$, ** $p < 0.01$. Data is shown as mean ± SEM, n=3 donors. 376.96 CAR (blue), VHH4 CAR (green), VHH5 CAR (yellow); donor 1 (circle), donor 2 (triangle), donor 3 (square).

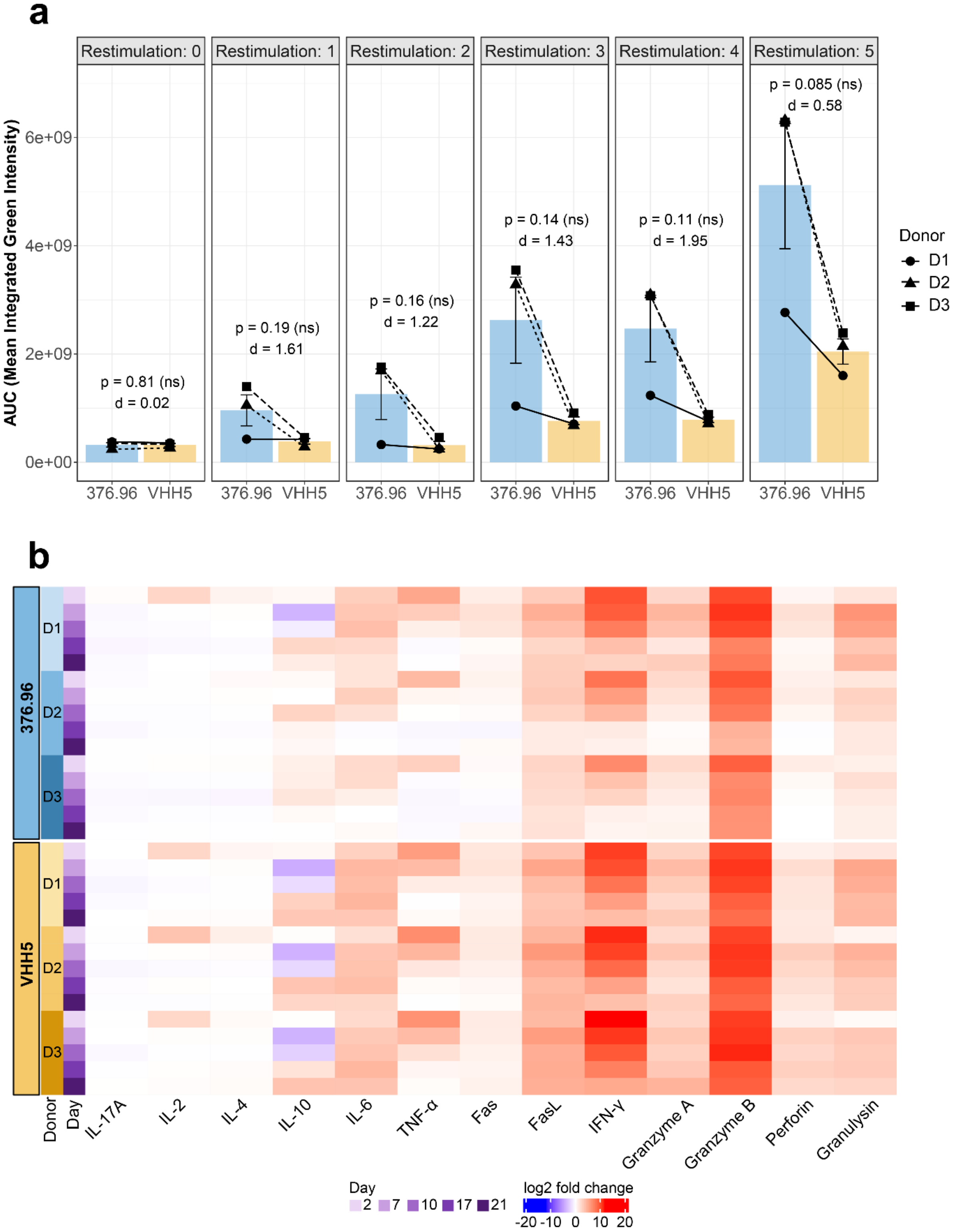

a
Restimulation: 0
Restimulation: 1
Restimulation: 2
Restimulation: 3
Restimulation: 4
Restimulation: 5
AUC (Mean Integrated Green Intensity)
6e+09
4e+09
2e+09
0e+00
p = 0.81 (ns)
d = 0.02
p = 0.19 (ns)
d = 1.61
p = 0.16 (ns)
d = 1.22
p = 0.14 (ns)
d = 1.43
p = 0.11 (ns)
d = 1.95
p = 0.085 (ns)
d = 0.58
376.96 VHH5
376.96 VHH5
376.96 VHH5
376.96 VHH5
376.96 VHH5
376.96 VHH5
Donor
D1
D2
D3
b
376.96
D1
D2
D3
VHH5
D1
D2
D3
Donor
Day
IL-17A
IL-2
IL-4
IL-10
IL-6
TNF-α
Fas
FasL
IFN-γ
Granzyme A
Granzyme B
Perforin
Granulysin
Day
2 7 10 17 21
log2 fold change
-20 -10 0 10 20

**Figure S3. Cytotoxicity and cytotoxic molecule production profiles of CAR T-cells after restimulation with HSJD-DIPG-007 cells. (a)** Bar graphs representing AUC of mean integrated green intensity (green signal) measurements, divided over each restimulation, of co-culture between HSJD-DIPG-007 and CAR T-cells. Data is represented as mean AUC ± SEM; n=3 donors. Statistical significance was determined by paired two-tailed t-test comparing conditions within donors, per restimulation. Effect size is reported as Cohen’s d (paired); ns = not significant ($p \geq 0.05$). **(b)** Heatmap representing log2 fold change of cytotoxic molecule concentration after co-culture of 376.96 (blue) or VHH5 (yellow) CAR T-cells with HSJD-DIPG-007. Fold change was calculated as difference in concentration between co-culture conditions containing CAR to conditions containing untransduced T cells. Sample rows are grouped by binder, donor, and timepoint. Key: gradient from light to dark purple as timepoint increases (days 2, 7, 10, 17, and 21); fold change blue = decrease from baseline, white = no change, red = increase.

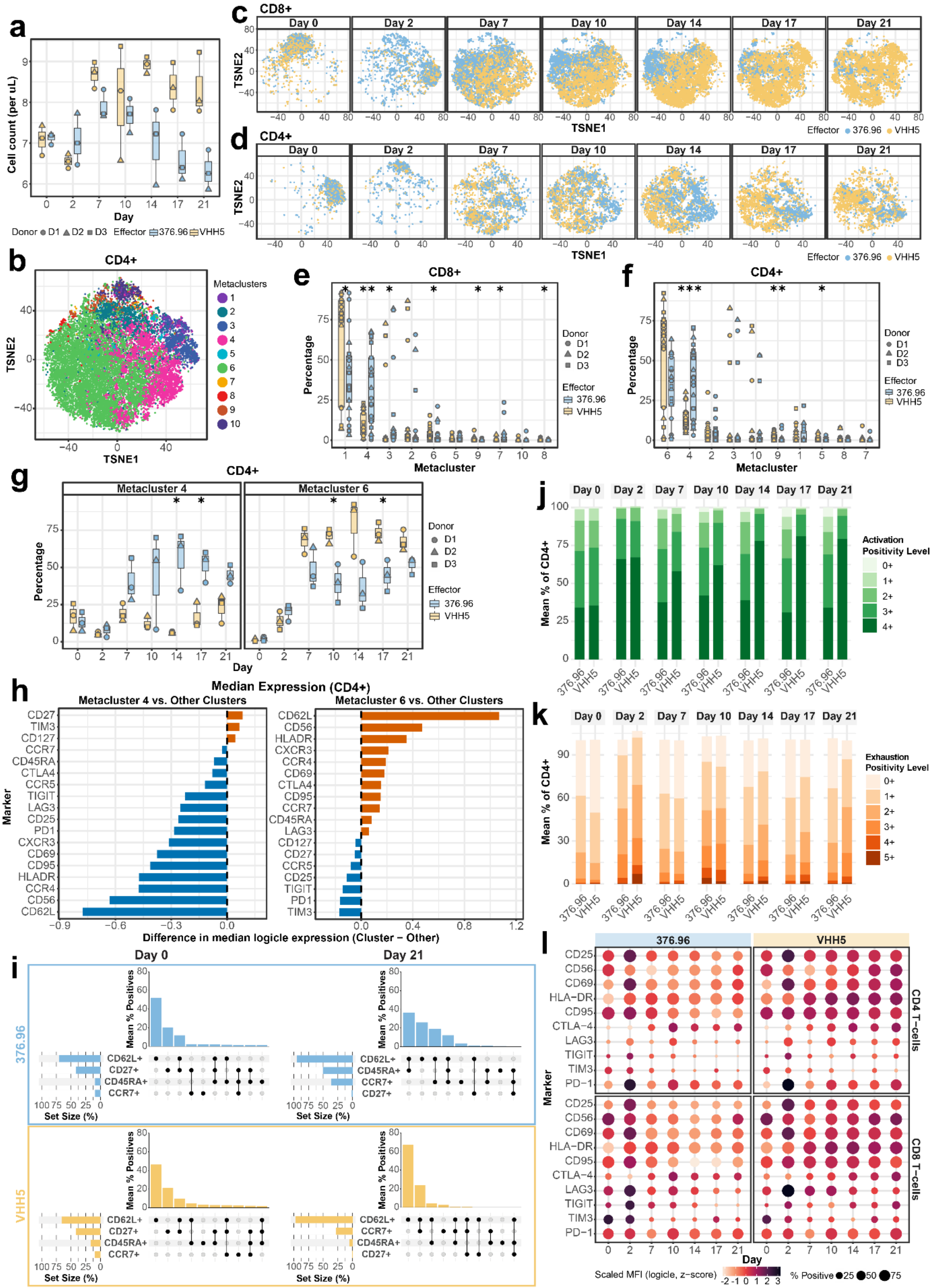

a
Cell count (per uL)
9
8
7
6
0 2 7 10 14 17 21
Day
Donor D1 D2 D3 Effector 376.96 VHH5
b
CD4+
TSNE2
40
0
−40
−40 0 40
TSNE1
Metaclusters
1
2
3
4
5
6
7
8
9
10
c
CD8+
Day 0 Day 2 Day 7 Day 10 Day 14 Day 17 Day 21
TSNE2
80
40
0
−40
−40 0 40 80
TSNE1
Effector 376.96 VHH5
d
CD4+
Day 0 Day 2 Day 7 Day 10 Day 14 Day 17 Day 21
TSNE2
40
0
−40
−40 0 40
TSNE1
Effector 376.96 VHH5
e
CD8+
* ** * * * * *
Percentage
75
50
25
0
1 4 3 2 6 5 9 7 10 8
Metacluster
Donor
D1
D2
D3
Effector
376.96
VHH5
f
CD4+
*** ** *
Percentage
75
50
25
0
6 4 2 3 10 9 1 5 8 7
Metacluster
Donor
D1
D2
D3
Effector
376.96
VHH5
g
CD4+
Metacluster 4
* *
Metacluster 6
* *
Percentage
75
50
25
0
0 2 7 10 14 17 21
0 2 7 10 14 17 21
Day
Donor
D1
D2
D3
Effector
376.96
VHH5
h
Median Expression (CD4+)
Metacluster 4 vs. Other Clusters
Marker
CD27
TIM3
CD127
CCR7
CD45RA
CTLA4
CCR5
TIGIT
LAG3
CD25
PD1
CXCR3
CD69
CD95
HLADR
CCR4
CD56
CD62L
−0.9 −0.6 −0.3 0.0
Metacluster 6 vs. Other Clusters
CD62L
CD56
HLADR
CXCR3
CCR4
CD69
CTLA4
CD95
CCR7
CD45RA
LAG3
CD127
CD27
CCR5
CD25
TIGIT
PD1
TIM3
0.0 0.4 0.8 1.2
Difference in median logicle expression (Cluster − Other)
i
Day 0
Day 21
376.96
Mean % Positives
80
60
40
20
0
CD62L+
CD27+
CD45RA+
CCR7+
100 75 50 25 0
Set Size (%)
Mean % Positives
80
60
40
20
0
CD62L+
CD45RA+
CCR7+
CD27+
100 75 50 25 0
Set Size (%)
VHH5
Mean % Positives
80
60
40
20
0
CD62L+
CD27+
CD45RA+
CCR7+
100 75 50 25 0
Set Size (%)
Mean % Positives
80
60
40
20
0
CD62L+
CCR7+
CD45RA+
CD27+
100 75 50 25 0
Set Size (%)
j
Day 0 Day 2 Day 7 Day 10 Day 14 Day 17 Day 21
Mean % of CD4+
100
75
50
25
0
376.96 VHH5
Activation Positivity Level
0+
1+
2+
3+
4+
k
Day 0 Day 2 Day 7 Day 10 Day 14 Day 17 Day 21
Mean % of CD4+
90
60
30
0
376.96 VHH5
Exhaustion Positivity Level
0+
1+
2+
3+
4+
5+
l
376.96
VHH5
Marker
CD4 T-cells
CD25
CD56
CD69
HLA−DR
CD95
CTLA−4
LAG3
TIGIT
TIM3
PD−1
CD8 T-cells
CD25
CD56
CD69
HLA−DR
CD95
CTLA−4
LAG3
TIGIT
TIM3
PD−1
0 2 7 10 14 17 21
0 2 7 10 14 17 21
Day
Scaled MFI (logicle, z−score)
-2 -1 0 1 2 3
% Positive 25 50 75

**Figure S4. VHH5 CAR T-cells exhibit a less differentiated and more activated phenotype following tumor exposure.** **(a)** Count of CD3+ cells, standardized to per uL, measured prior to each restimulation. **(b)** t-SNE of CD4+ T-cells, showing clusters identified by FlowSOM and ConsensusClusterPlus meta-clustering; all time points combined. **(c), (d)** t-SNE per time point (left to right) of CD8+ (**c**, top) and CD4+ (**d**, bottom) cells, driven by metaclusters identified in (**Figure 4a**). **(e), (f)** Relative donor-averaged contribution (%) of 376.96 and VHH5 CD8+ (e, left) and CD4+ (**f**, right) CAR T-cells across all clusters; all time points combined. Statistical significance was determined with an unpaired t-test on the logit-transformed percentages. **(g)** Relative donor-averaged contribution (%), across time points, of 376.96 and VHH5 CD4+ CAR T cells to key driving clusters 4 (left) and 6 (right). **(h)** Differential expression profiles of CD4+ T-cell differentiation, activation, and exhaustion markers in clusters 4 (left) and 6 (right), defined as the absolute difference of the logicle-transformed median of cells within the cluster versus the median of the median of all other clusters. **(i)** UpSet plots of the most abundant unique combinations of subset-associated markers on CD4+ 376.96 (top) and VHH5 (bottom) CAR T-cells at day 0 (left) and day 21 (right), quantified per donor, averaged, and scaled to 100%. **(j), (k)** Total co-positivity levels for activation-associated markers (CD25, CD56, CD69, HLA-DR) **(j)** and exhaustion-associated markers (CTLA-4, LAG3, TIGIT, TIM, PD-1) **(k)** across all time points (left to right) on CD4+ cells, quantified per donor, averaged, and scaled to 100%. **(l)** Bubble plot of MFI (logicle, z-scaled; gradient) with percentage of cells positive for each marker (size) in 376.96 (left) and VHH5 (right) CAR T-cells, for CD4+ (top) and CD8+ (bottom) T-cell populations. Data shown is the mean across donors. n = 3 donors throughout. Not significant = $p \geq 0.05$ (not shown), * $p < 0.05$, ** $p < 0.01$, *** $p < 0.001$. Donor 1 (D1) = circle, donor 2 (D2) = triangle, donor 3 (D3) = square. 376.96 = blue, VHH5 = yellow.

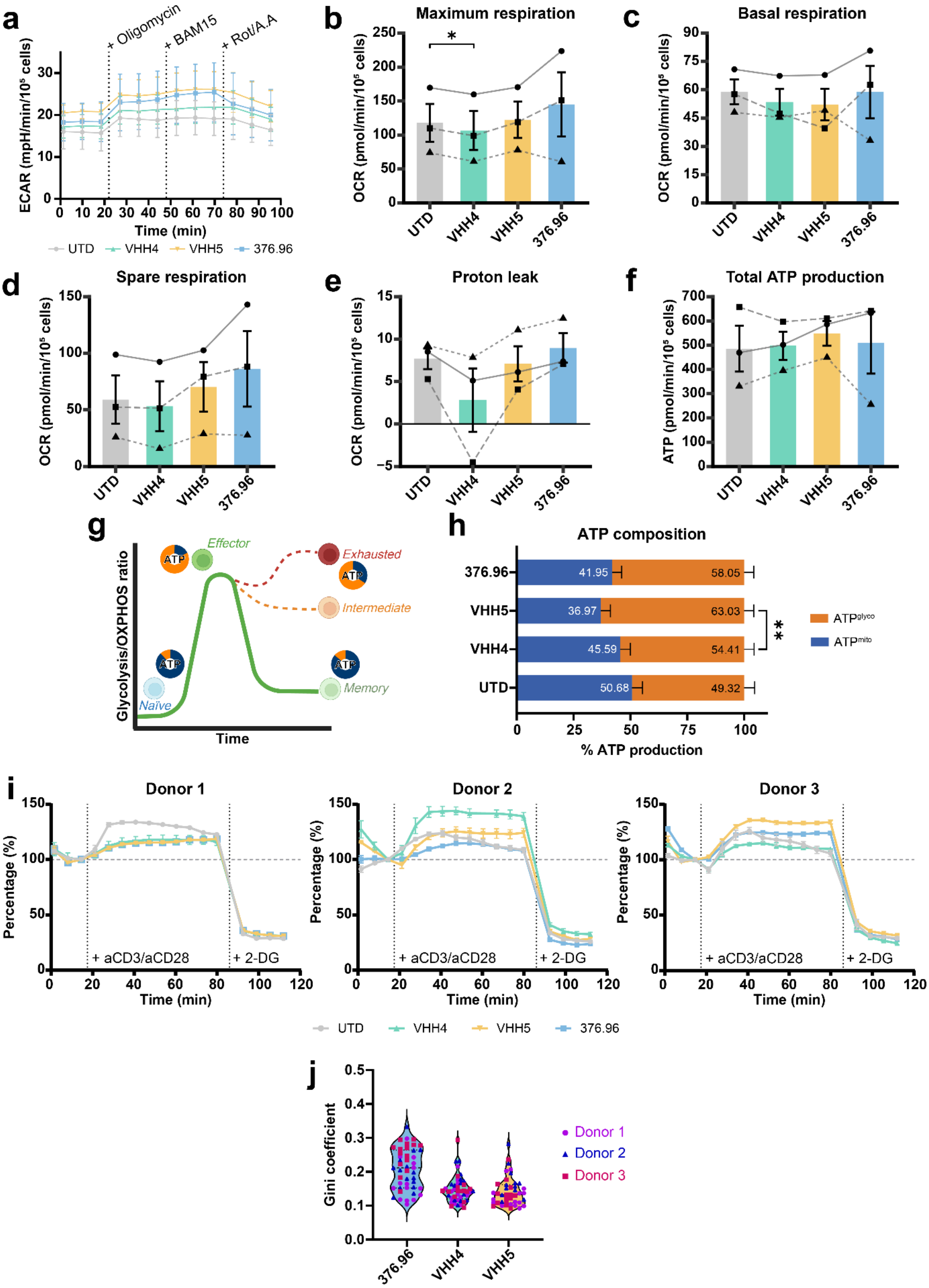


a
ECAR (mpH/min/$10^5$ cells)
+ Oligomycin
+ BAM15
+ Rot/A.A
0 10 20 30
0 10 20 30 40 50 60 70 80 90 100
Time (min)
UTD
VHH4
VHH5
376.96
b
Maximum respiration
OCR (pmol/min/$10^5$ cells)
0 50 100 150 200 250
*
UTD VHH4 VHH5 376.96
c
Basal respiration
OCR (pmol/min/$10^5$ cells)
0 15 30 45 60 75 90
UTD VHH4 VHH5 376.96
d
Spare respiration
OCR (pmol/min/$10^5$ cells)
0 50 100 150
UTD VHH4 VHH5 376.96
e
Proton leak
OCR (pmol/min/$10^5$ cells)
−5 0 5 10 15
UTD VHH4 VHH5 376.96
f
Total ATP production
ATP (pmol/min/$10^5$ cells)
0 100 200 300 400 500 600 700
UTD VHH4 VHH5 376.96
g
Glycolysis/OXPHOS ratio
Time
Naïve
ATP
Effector
ATP
Exhausted
ATP
Intermediate
Memory
ATP
h
ATP composition
376.96 41.95 58.05
VHH5 36.97 63.03
VHH4 45.59 54.41
UTD 50.68 49.32
**
0 25 50 75 100
% ATP production
$ATP^{glyco}$
$ATP^{mito}$
i
Donor 1
Percentage (%)
0 50 100 150
+ aCD3/aCD28
+ 2-DG
0 20 40 60 80 100 120
Time (min)
Donor 2
Percentage (%)
0 50 100 150
+ aCD3/aCD28
+ 2-DG
0 20 40 60 80 100 120
Time (min)
Donor 3
Percentage (%)
0 50 100 150
+ aCD3/aCD28
+ 2-DG
0 20 40 60 80 100 120
Time (min)
UTD
VHH4
VHH5
376.96
j
Gini coefficient
0.0 0.1 0.2 0.3 0.4 0.5
376.96 VHH4 VHH5
Donor 1
Donor 2
Donor 3

**Figure S5. Activation and aggregation profiles of scFv and VHH CAR T-cells vary at baseline. (a)** Metabolic profiling kinetics of T-cells, measured as extracellular acidification rate (ECAR; mpH/min/$10^5$ cells). **(b)** Maximum respiration, **(c)** basal respiration, **(d)** spare respiration, and **(e)** proton leak of T-cells during metabolic profiling, measured as oxygen consumption rate (OCR; pmol/min/$10^5$ cells). Statistical significance was determined by repeated measures one-way ANOVA with Geisser-Greenhouse correction, followed by Tukey’s post-hoc test; not significant $p \geq 0.05$ (not shown), * $p < 0.05$. **(f)** Total ATP production of T-cells (glycolysis and OXPHOS, combined) as pmol/min/$10^5$ cells. **(g)** ATP production profiles of T-cells in different differentiation states. Adapted from Tang *et al*. (2026).[27] **(h)** Relative contribution of OXPHOS ($ATP^{mito}$, dark blue) and glycolysis ($ATP^{glyco}$, orange) to total ATP production in T-cells at baseline. Statistical significance was calculated on the $ATP^{glyco}$ dataset only, as a repeated measures one-way ANOVA with Geisser-Greenhouse correction, followed by Tukey’s post-hoc test; not significant $p \geq 0.05$ (not shown), ** $p < 0.05$. **(i)** Kinetics graphs, per donor, showing the deviation of metabolic activity from baseline (time point 3) of T-cells during the T-cell activation assay. **(j)** Violin plot showing distribution of CAR expression on the surface of CAR T-cells, quantified with the Gini coefficient. All datapoints (n=15 cells all donors and constructs, VHH5 donor 2 n=12 cells) shown. Donor 1 = pink circle, donor 2 = blue triangle, donor 3 = red square.
